# GABA Pretreatment Enhances Liver Regeneration Following Partial Hepatectomy in Aged Mice

**DOI:** 10.64898/2026.12.22.775949

**Authors:** Fatima K. Rehman, Toshiyuki Hata, Lu Kang, Laura J. Lewis-Tuffin, Daniel Serie, Karen R. Jansen-West, Xue Wang, Brandy Edenfield, Yaohua Ma, Yan W. Asmann, E. Aubrey Thompson, Leonard Petrucelli, Tamar Tchkonia, James L. Kirkland, Denise M. Harnois, Justin H. Nguyen

## Abstract

Liver regenerative capacity declines with age, limiting recovery following hepatic injury or surgical resection. We investigated whether pretreatment with γ-aminobutyric acid (GABA) enhances the regenerative competence of aged hepatocytes by modifying their cell-cycle-associated state before exposure to a regenerative stimulus. 24-month old aged mice received GABA for seven days before undergoing two-thirds partial hepatectomy (PH). Compared with untreated aged mice, GABA-pretreated aged mice exhibited increased Ki67 and phosphorylated histone H3 (pHH3) expression following PH, accompanied by enhanced earlier liver mass recovery. GABA pretreatment increased cytoplasmic cyclin B1 expression before PH, followed by increased nuclear cyclin A and pHH3 expression after PH. Following isolation, untreated aged hepatocytes exhibited early enrichment of the S-phase-associated population in culture, whereas GABA-pretreated hepatocytes exhibited greater representation of the G2/M-associated population, consistent with a state of enhanced premitotic competence. Furthermore, primary hepatocytes isolated from GABA-pretreated aged mice exhibited enhanced growth-associated activity in culture, and increased expression of cell-cycle regulatory proteins. GABA-pretreated hepatocytes also demonstrated increased susceptibility to paclitaxel, providing complementary functional evidence of altered cell-cycle-associated responsiveness. Transcriptomic analyses revealed changes in genes and regulatory networks associated with cell-cycle progression, checkpoint regulation, mitosis, and ploidy. Collectively, these findings support a model in which transient GABA pretreatment primes aged hepatocytes for a more rapid response to regenerative stimuli, potentially reducing the time for cell-cycle progression required following hepatic resection. Pharmacological enhancement of hepatocyte regenerative competence may represent a promising strategy for mitigating age-associated impairment of liver regeneration, with potential implications for hepatic surgery and liver transplantation.

## Introduction

The remarkable regenerative capacity of the liver has traditionally been attributed to the ability of quiescent hepatocytes to reenter the cell cycle following injury or surgical resection [1]. However, liver regeneration is now recognized as a highly coordinated process involving hepatocyte hypertrophy, proliferation, metabolic adaptation, transcriptional reprogramming, and communication between parenchymal and nonparenchymal cell populations [2–4]. Recent single-cell transcriptomic and functional studies have highlighted the considerable plasticity of regenerating hepatocytes and the importance of intercellular metabolic signaling in coordinating regenerative activity with the maintenance of hepatic function [3, 4].

The regenerative capacity of hepatocytes declines with age, compromising recovery following liver injury, surgical resection, and transplantation. Although aged hepatocytes retain the ability to reenter the cell cycle in response to mitogenic stimuli, their progression through subsequent proliferative phases is often delayed or impaired [5–8]. This decline has been associated with dysregulation of cell-cycle regulatory pathways, altered growth factor responsiveness, cellular senescence, metabolic dysfunction, and changes in the hepatic microenvironment. Nevertheless, accumulating evidence suggests that age-associated impairment of liver regeneration is at least partially reversible. Increased hepatic expression of the transcription factor FoxM1B and administration of growth hormone enhance hepatocyte proliferation in aged mice, while serotonergic stimulation improves regenerative capacity through vascular endothelial growth factor (VEGF)-dependent restoration of hepatic sinusoidal architecture [9–11]. More recent studies have identified age-associated alterations in hepatic cellular composition and transcriptional profiles and demonstrated that modulation of genetic, metabolic, and intercellular signaling pathways can improve regenerative responsiveness in aged livers [12–15]. Collectively, these findings suggest that diminished regenerative capacity in aged hepatocytes may reflect, in part, a modifiable cellular state rather than an irreversible loss of proliferative potential.

γ-Aminobutyric acid (GABA), traditionally recognized as a major inhibitory neurotransmitter in the central nervous system, also regulates cellular physiology beyond neurotransmission. GABAergic signaling influences membrane potential, cell volume, growth factor responsiveness, differentiation, and cell-cycle progression. In embryonic and neural crest stem cells, GABA-A receptor signaling restricts proliferation through cell-cycle checkpoint mechanisms involving the histone variant H2AX [16]. In contrast, GABA induces osmotic swelling and promotes recruitment of neonatal neural precursors into the cell cycle in the presence of epidermal growth factor [17]. GABAergic signaling has also been implicated in the regulation of neural stem cell quiescence and pancreatic β-cell proliferation [18, 19]. These observations suggest that GABA regulates cellular proliferative competence in a context-dependent manner, influencing both cell-cycle entry and subsequent progression rather than functioning exclusively as a mitogenic or antiproliferative signal.

Increasing evidence supports an important physiological role for GABA in the liver. Hepatocytes produce and release GABA in response to changes in membrane potential and metabolic status, thereby influencing hepatic vagal signaling, systemic glucose homeostasis, and insulin sensitivity [20, 21]. Exogenous GABA has also been shown to attenuate hepatic steatosis, inflammation, and insulin resistance through modulation of macrophage activation and inflammatory signaling [22]. Our previous investigations demonstrated that preemptive administration of GABA protects mice against experimentally induced severe liver injury, accompanied by reduced hepatocellular apoptosis and necrosis, preservation of mitochondrial integrity, and modulation of cell survival-associated signaling pathways [23]. Together, these findings indicate that GABA influences both hepatocellular physiology and the hepatic microenvironment, although its potential to modify the regenerative competence of aged hepatocytes remains incompletely understood.

Interestingly, earlier investigations demonstrated that exogenous GABA administration can impair hepatic regeneration following partial hepatectomy (PH) in rats. GABA exposure was associated with reduced hepatic polyamine accumulation, protein synthesis, and liver mass recovery, despite relatively preserved DNA synthesis [24, 25]. GABAergic signaling has also been associated with alterations in hepatocyte membrane potential and inhibition of proliferation in malignant hepatocyte models [26, 27]. These seemingly contrasting observations raise the possibility that the effects of GABA on hepatic regeneration depend on the timing and duration of exposure, the physiological state of hepatocytes, and the presence of subsequent regenerative stimuli. Given its capacity to influence both cell-cycle entry and progression, we reasoned that transient GABA exposure might recruit aged hepatocytes into a cellular state permissive for proliferation, thereby enhancing their responsiveness to a subsequent regenerative stimulus while avoiding the potentially inhibitory effects of continued GABA administration during recovery.

We therefore hypothesized that GABA pretreatment could enhance the regenerative competence of aged hepatocytes by modulating cell-cycle-associated gene and protein expression before exposure to a regenerative stimulus. To investigate this hypothesis, we examined the effects of GABA pretreatment using complementary *in vivo* and *in vitro* experimental approaches. Hepatic regenerative responses following two-thirds PH were evaluated in young and aged mice through assessment of liver mass recovery, hepatocyte morphology, DNA synthesis, and expression of proliferation- and mitosis-associated proteins. In parallel, primary hepatocytes isolated from GABA-pretreated and untreated mice were examined for growth-associated activity, temporal changes in cell-cycle-associated protein expression, and sensitivity to antimitotic treatment. Transcriptomic analyses were performed to identify alterations in hepatic gene-expression patterns associated with GABA pretreatment and subsequent regeneration.

Our findings demonstrate that GABA pretreatment enhances hepatocellular proliferative and mitotic activity and improves early liver mass recovery following PH in aged mice. Furthermore, the enhanced growth-associated activity and altered cell-cycle protein expression observed in isolated hepatocytes suggest that the effects of GABA pretreatment persist beyond the intact hepatic environment. Collectively, these findings support a model in which transient pharmacological priming with GABA enhances the regenerative responsiveness of aged hepatocytes and may represent a potential strategy for attenuating age-associated impairment of liver regeneration.

## Methods

Additional experimental procedures, reagent specifications, instrument settings, and analytical methods are provided in the Supplemental Methods. A complete list of antibodies and their experimental applications is provided in Supplemental Table S3.

### Animals

Young male inbred C57BL/6 mice (2–6 months of age; Harlan Laboratories, Inc.) and aged male inbred C57BL/6 mice (20–24 months of age; National Institute on Aging) were housed under specific pathogen-free conditions with a 12-hour light/dark cycle and free access to food and water. All experimental protocols were approved by the Institutional Animal Care and Use Committee at Mayo Clinic (Protocol Nos. A68412 and A1233-16) and performed in accordance with institutional guidelines and ARRIVE reporting recommendations.

### Experimental design and GABA administration

Mice were assigned to experimental groups according to age and pretreatment condition. The principal groups comprised young control (YC), aged control (OC), and GABA-pretreated aged (OG) mice. Additional saline- and α-aminobutyric acid (AABA)-treated groups and corresponding young treatment groups were included in selected experiments. Mice received intraperitoneal injections of 500 µmol γ-aminobutyric acid (GABA) or 500 µmol AABA dissolved in 0.5 mL saline, or 0.5 mL saline alone, daily for seven days and 10 minutes before partial hepatectomy (PH) or hepatocyte isolation, as previously described [23], consistent with previous findings [17]. Untreated control mice received no pretreatment injections. Systemic GABA administration was discontinued following PH or hepatocyte isolation. Body weights were recorded before and after the pretreatment period and at designated postoperative collection timepoints.

### Mouse 2/3 partial hepatectomy and assessment of liver regeneration

Two-thirds PH was performed under isoflurane anesthesia as previously described [28, 29]. Briefly, the left lateral and median hepatic lobes were resected following ligation at their bases. Perioperative and postoperative care was provided according to institutional guidelines, including subcutaneous administration of buprenorphine (0.05 mg/kg) before surgery and every 12 hours for two days following surgery. Liver specimens were obtained before PH, at 2 hours following PH (designated Day 0), and at designated timepoints through Day 7. Additional specimens collected at 36 and 48 hours following PH were used for selected molecular and histological analyses. Relative liver mass recovery was calculated as the weight of the liver remnant at tissue collection divided by the estimated original liver weight, expressed as a percentage. Original liver weight was estimated from the combined weight of the resected hepatic lobes, assuming 70% resection. Serum biochemical parameters and liver histology were evaluated to assess physiological responses to the pretreatment regimens.

### Bromodeoxyuridine (BrdU) administration

To assess DNA synthesis during the pretreatment period, mice received bromodeoxyuridine (BrdU; 1 mg/mL) in drinking water concurrently with daily intraperitoneal administration of GABA or AABA (51 mg in 0.5 mL saline/mouse/day), or saline alone, for seven days. On Day 8, mice were euthanized without PH, and liver tissues were harvested for immunohistochemical assessment of nuclear BrdU incorporation.

### Primary hepatocyte isolation and culture

Primary hepatocytes were isolated from young and aged mice using a two-step collagenase perfusion method. Following perfusion with 0.05% collagenase through the portal vein, dissociated liver cells were centrifuged three times at 50 × g for 1 minute to obtain a hepatocyte-enriched fraction. Cell viability was assessed by trypan blue exclusion, and hepatocyte purity ranged from 70% to 95%, as determined by flow cytometry. Hepatocytes were maintained on collagen-coated culture plates in a 1:1 mixture of DMEM and HepatoZYME medium supplemented with 10% fetal bovine serum (FBS) and antibiotic–antimycotic solution at 37°C in a humidified atmosphere containing 5% CO₂. Freshly isolated hepatocytes were processed immediately or maintained in culture for subsequent experimental analyses.

### Assessment of hepatocyte growth-associated activity

Changes in adherent cellular biomass were assessed using the crystal violet assay. Primary hepatocytes were seeded in collagen-coated 96-well plates in triplicate at a density of 5 × 10³ cells/well. At designated timepoints, cells were fixed with methanol, stained with 1% crystal violet, and quantified spectrophotometrically at 650 nm following dye elution. Relative adherent cellular biomass was calculated by normalizing absorbance at each collection timepoint to the initial 2-hour measurement. Measurements were obtained over a 48-hour culture period. The assay was used as a growth-associated readout reflecting changes in adherent cell number, survival, attachment, and cellular biomass.

### Flow cytometric analysis of hepatocyte DNA content

Primary hepatocytes were collected immediately following isolation and at designated timepoints during culture, fixed in 70% ethanol, and stained with propidium iodide (50 µg/mL) in the presence of RNase A (100 µg/mL) and Triton X-100 (0.25%). Samples were incubated for 45 minutes at 37°C in the dark and analyzed using a BD FACSort flow cytometer and CellQuest software (BD Biosciences). Cellular aggregates were excluded by doublet discrimination, and DNA-associated fluorescence was analyzed using the FL2 detector. DNA-content distributions were classified into G0/G1-associated, S-associated, G2/M-associated, and higher-DNA-content (XN) populations. Measurements from two experimental series were combined at shared timepoints, with nonoverlapping measurements retained at their original collection times. Given the physiological polyploidy of hepatocytes, DNA-content populations were interpreted in conjunction with cell-cycle-associated protein expression rather than as definitive assignments of individual cell-cycle phases.

### Flow cytometric analysis of cell-cycle-associated proteins

Primary hepatocytes were seeded in six-well plates in duplicate at a density of 5 × 10⁴ cells/well and collected at designated timepoints following isolation. Cells were fixed in methanol and incubated with primary antibodies against cyclin D1 (1:500), cyclin B1 (1:500), and phosphorylated histone H3 at serine 10 (pHH3; 1:1000), followed by incubation with corresponding fluorescent secondary antibodies. Cyclin D1, cyclin B1, and pHH3 immunoreactivity was detected using Alexa Fluor 488, Alexa Fluor 568, and Alexa Fluor 647, respectively. Samples were analyzed using a BD FACSAria II flow cytometer and FACSDiva software (version 8.0). Hepatocyte-enriched populations were selected using forward- and side-scatter characteristics, followed by scatter-based aggregate discrimination. Unstained and multicolor staining controls were included. Marker positivity was expressed as the percentage of events within the corresponding gated parent population. Detailed gating procedures, fluorescence detection settings, and sample-specific event counts are provided in the Supplemental Methods.

### Paclitaxel treatment

To evaluate whether GABA pretreatment altered susceptibility to mitotic disruption, primary hepatocytes isolated from young and aged mice were cultured in the presence or absence of 20 nM paclitaxel (Taxol) and assessed over 48 hours using the crystal violet assay and flow cytometry. The proportion of events within the sub-G1 DNA-content population was used as an apoptosis-associated indicator of DNA fragmentation. Paclitaxel-treated cultures were compared with corresponding untreated cultures within each pretreatment group.

### Histology and immunohistochemistry

Formalin-fixed, paraffin-embedded liver sections (5 µm) were stained with hematoxylin and eosin for histological assessment or processed for immunohistochemistry. Following deparaffinization and heat-induced antigen retrieval in citrate buffer (pH 6.0), sections were incubated overnight at 4°C with primary antibodies against cyclins A, B1, and D1 (1:500), pHH3 (1:1000), and Ki67 (1:1000). Immunoreactivity was visualized using chromogenic detection procedures detailed in the Supplemental Methods, including the avidin–biotin–peroxidase complex method and 3,3′-diaminobenzidine (DAB). Sections were counterstained with hematoxylin and examined by light microscopy.

### Digital image analysis and nuclear morphometry

Stained liver sections were digitally scanned using an Aperio ScanScope XT slide scanner at ×20 objective magnification. Quantitative image analysis was performed using Aperio ImageScope and Spectrum software with modified nuclear, color deconvolution, and colocalization algorithms. Positive cytoplasmic immunoreactivity was defined as medium or high staining intensity for cyclins A and B1, whereas positive nuclear immunoreactivity was defined as weak (1+) or greater staining intensity for cyclin A, cyclin D1, Ki67, and pHH3. Nuclear morphometric measurements were obtained from digitally scanned H&E and pHH3 stained liver sections using the Aperio IHC Nuclear Algorithm. Average nuclear cross-sectional area (µm²) and nuclear density (nuclei/mm²) were determined from software-generated nuclear counts and analyzed tissue areas.

### Immunofluorescence staining and confocal microscopy

Immunofluorescence staining was used to examine the expression and subcellular localization of selected cell-cycle-associated proteins. Fluorescently labeled specimens were examined using a Zeiss LSM 880 confocal microscope equipped with ×10 or ×40 objectives. Fluorescence channels were acquired sequentially, with detector gain settings established using YC specimens to minimize saturation and maintained across corresponding experimental groups. Detailed staining and acquisition parameters are provided in the Supplemental Methods.

### Protein extraction and Western blotting

Protein extracts were prepared from frozen liver tissue and cultured primary hepatocytes using RIPA or urea/SDS-based lysis buffers supplemented with protease and phosphatase inhibitors. Protein concentrations were determined using a bicinchoninic acid assay (Thermo Fisher Scientific). Proteins were separated by SDS-PAGE, transferred to nitrocellulose membranes, and incubated overnight at 4°C with appropriate primary antibodies, followed by incubation with HRP-conjugated secondary antibodies. Immunoreactive bands were visualized by chemiluminescent detection and autoradiographic film exposure, as previously described [30]. Band intensities were quantified using NIH ImageJ software and normalized to GAPDH, where applicable. Ponceau staining was additionally evaluated as a measure of total protein loading where available.

### RNA extraction and gene-expression profiling

RNA extraction and gene-expression profiling were performed by the Biospecimens Accessioning and Processing and Gene Expression cores at Mayo Clinic, Rochester, Minnesota.

Total RNA was extracted from frozen liver tissues using the RNeasy kit (Qiagen). RNA concentration and integrity were assessed before complementary DNA synthesis and generation of biotin-labeled complementary RNA using the BioArray HighYield RNA Transcript Labeling Kit (Enzo). Fragmented cRNA was hybridized overnight at 45°C to Affymetrix Mouse Genome 430 2.0 arrays, followed by washing and scanning according to the manufacturer’s protocols.

### Microarray data analysis and functional pathway analysis

Microarray intensity data were processed using Bioconductor and normalized using the robust multiarray average (RMA) method [31]. Differentially expressed probe sets were identified by comparative analysis of experimental groups using expression-ratio and statistical significance thresholds. Probe sets classified as absent in both comparison groups were excluded from subsequent analyses. To investigate transcriptional alterations associated with GABA pretreatment and regenerative responsiveness, expression profiles of 851 cell-cycle-associated probe sets and a focused subset of 150 G2/M-associated expression entries were examined across YC, OC, and OG liver specimens obtained before and after PH. Hierarchical clustering was performed using Cluster 3.0, and expression profiles were visualized using Java TreeView.

Differentially expressed genes were subjected to Ingenuity Pathway Analysis (IPA; QIAGEN) to examine biological processes and molecular interaction networks associated with cell-cycle progression, checkpoint regulation, mitosis, and cytokinesis. Molecular interaction networks were constructed using the IPA Grow and Path Explorer tools. Additional functional enrichment analyses were performed as described in the Supplemental Methods. Microarray data were deposited in the EMBL-EBI ArrayExpress repository under accession number E-MTAB-2810.

### Statistical analysis

Quantitative experimental data are presented as mean ± standard error of the mean (SEM), unless otherwise indicated. Individual animals or primary hepatocyte preparations derived from independent animals were considered biological experimental units. Technical replicate measurements were averaged within biological samples where applicable. Statistical analyses were performed using GraphPad Prism software (GraphPad Software). Comparisons between two groups were performed using Student’s t-tests, whereas comparisons involving multiple experimental factors were evaluated using analysis of variance (ANOVA), as appropriate. Sample sizes, statistical comparisons, and significance levels are indicated in the corresponding figure legends. A p-value of less than 0.05 was considered statistically significant.

## Results

### GABA Pretreatment Enhances Liver Regeneration in Aged Mice

To investigate whether GABA pretreatment enhances the regenerative capacity of aged livers, two-thirds partial hepatectomy (PH) was performed in 24-month-old mice following seven days of GABA administration (Figure 1A). Young control (YC), aged control (OC), and GABA-pretreated aged (OG) mice were examined before PH, at 2 h following PH, and daily through Day 7 using a previously established model of liver regeneration [28, 29]. GABA administration was discontinued following PH, as continued GABA exposure during the regenerative period has previously been reported to inhibit hepatic regeneration (Figure 1A) [24, 25].

**Figure 1.**
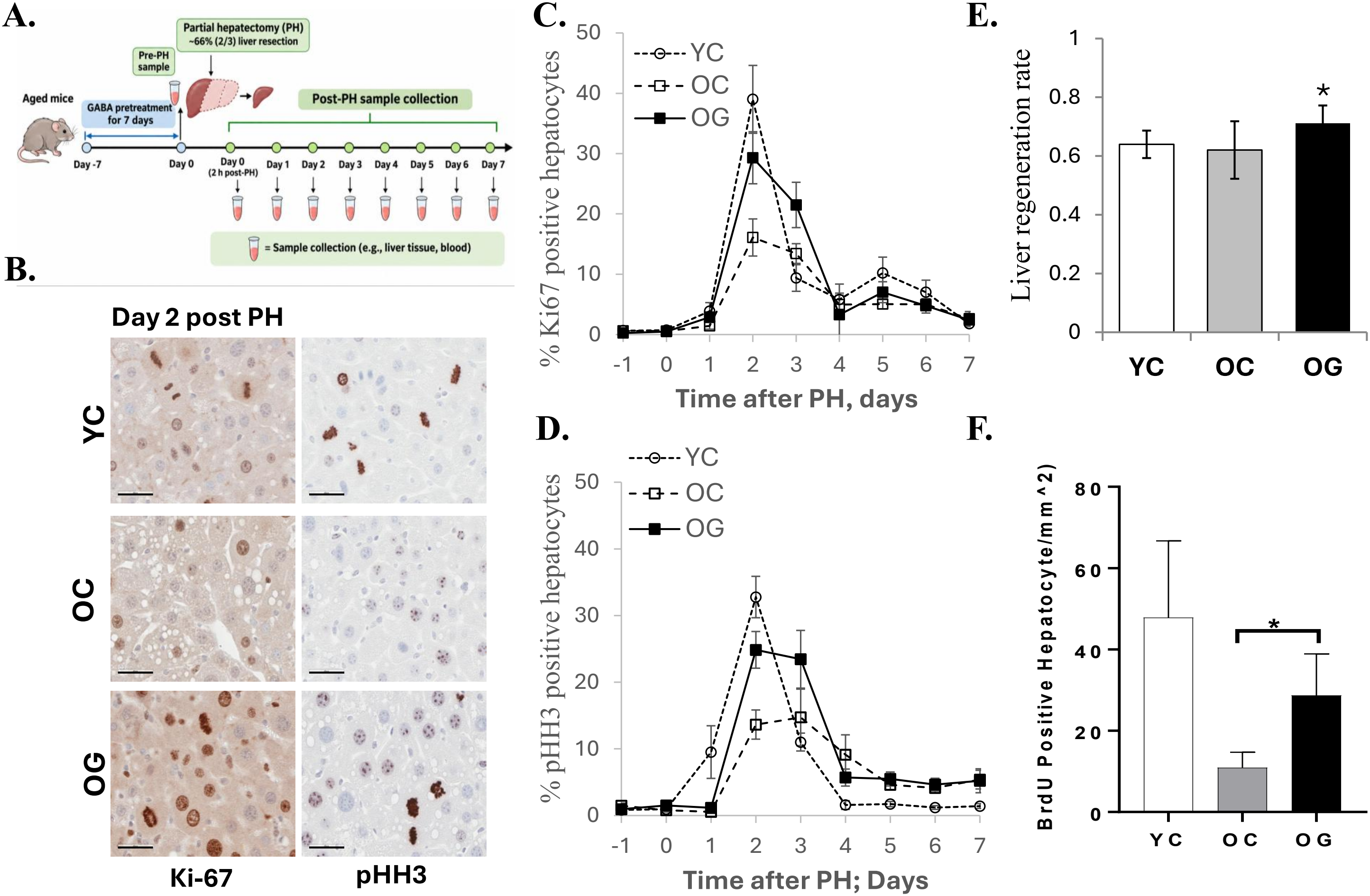
GABA pretreatment enhances liver regeneration following partial hepatectomy in aged mice. **A**. Schematic representation of the experimental design. Mice received γ-aminobutyric acid (GABA) pretreatment for 7 days before undergoing two-thirds partial hepatectomy (PH). Liver specimens were obtained before PH, at 2 h following PH (Day 0), and daily through Day 7. GABA administration was discontinued following PH. B. Representative immunohistochemical images of Ki67 and phosphorylated histone H3 (pHH3) expression in liver sections obtained from young control (YC), aged control (OC), and GABA-pretreated aged (OG) mice on Day 2 following PH. Scale bars, 40 µm. **C. & D.** Temporal changes in the percentage of Ki67-positive (**C**.) and pHH3-positive (**D**.) hepatocytes before and following PH, quantified using whole-slide digital image analysis with Aperio ImageScope software. GABA pretreatment enhanced proliferative and mitotic responses in aged livers relative to untreated aged controls, with a more sustained regenerative response than that observed in young mice. Data are presented as mean ± SEM (n = 6 mice/group/time point). **E.** Relative liver mass recovery on Day 2 following PH, calculated as the ratio of remnant liver weight to estimated original liver weight (resected liver weight/0.70). GABA-pretreated aged mice exhibited greater early liver mass recovery than untreated aged mice. Data are presented as mean ± SEM (n = 8 mice/group). **F.** Quantification of bromodeoxyuridine (BrdU)-positive hepatocytes following 7 days of GABA pretreatment and BrdU administration in drinking water, before PH. Nuclear BrdU immunoreactivity was quantified using whole-slide digital image analysis and expressed as the number of BrdU-positive hepatocytes per mm². OG livers exhibited increased BrdU incorporation relative to OC livers, consistent with DNA synthesis during the pretreatment period. Representative images are presented in Supplemental Figure S3. Data are presented as mean ± SD (n = 5 mice/group). *P < 0.05 versus OC.

Hepatocyte proliferative and mitotic responses were assessed by immunohistochemical detection of Ki67, a marker of cycling cells, and phosphorylated histone H3 (pHH3), a marker associated with mitosis (n = 6 mice/group/timepoint). Representative liver sections obtained on Day 2 following PH demonstrated pronounced nuclear immunoreactivity for both markers in YC livers, whereas substantially fewer positively stained hepatocytes were observed in OC livers, consistent with the age-associated decline in hepatic regenerative capacity. GABA pretreatment increased the proportion of Ki67- and pHH3-positive hepatocytes in aged livers relative to untreated aged controls (Figure 1B–D).

Temporal analysis revealed distinct regenerative responses among the three experimental groups. YC livers exhibited a pronounced increase in Ki67 and pHH3 immunoreactivity during the early regenerative period, whereas the response in OC livers was markedly attenuated. OG livers demonstrated increased and more sustained proliferative and mitotic activity relative to OC livers, although this response was slightly reduced but sustained longer compared to that observed in YC livers (Figure 1C & D). For example, on Day 2 following PH, Ki67-positive hepatocytes constituted 39.0% of the analyzed hepatocyte population in YC livers, compared with only 16.1% in OC livers. GABA pretreatment increased Ki67 positivity in aged livers to 29.3% (Figure 1C). A comparable response was observed for pHH3, with 32.8%, 13.7%, and 24.9% positive hepatocytes in YC, OC, and OG livers, respectively (Figure 1D). Thus, GABA pretreatment was associated with an approximately 82% increase in both Ki67- and pHH3-positive hepatocytes relative to untreated aged controls (Figure 1B–D). Additional aged mice treated with saline or AABA, a structural analogue of GABA, did not exhibit comparable increases in Ki67 or pHH3 immunoreactivity relative to OC mice (data not shown). These findings suggest that GABA pretreatment partially restores the regenerative responsiveness of aged hepatocytes similar to those in young livers.

Consistent with the increased expression of proliferation- and mitosis-associated markers, GABA-pretreated aged mice exhibited greater early liver mass recovery following PH (Figure 1E). Similarly, on Day 2, relative liver mass recovery reached approximately 71.2% in OG mice, compared with 62.1% in OC mice and 64.0% in YC mice (Figure 1F). These findings provide physiological evidence of enhanced early liver mass recovery following GABA pretreatment.

Changes in body weight during the pretreatment period were comparable between GABA-treated mice and the corresponding injection-control groups (Supplemental Figure S1A) and histological examination revealed no overt GABA-associated alterations in hepatic architecture (Supplemental Figure S1B). Furthermore, serum biochemical profiles between the groups remained unchanged as well (Supplemental Table S1) [32]. Collectively, these findings demonstrate that transient GABA pretreatment enhances the proliferative and mitotic responses of aged livers following PH, accompanied by improved early liver mass recovery. As GABA administration was discontinued at the time of PH, these observations prompted us to investigate whether GABA pretreatment establishes a cellular state of enhanced regenerative competence in aged hepatocytes before regenerative demand arises.

### GABA Pretreatment Alters the Cell-Cycle-Associated State of Aged Hepatocytes Prior to Partial Hepatectomy

Having established that GABA pretreatment enhances the regenerative response of aged livers, we next investigated whether GABA induces cellular changes before renewal demand arises. Immunohistochemical analysis of cell-cycle-associated proteins was performed in liver sections obtained from YC, OC, and OG mice before PH and at 36 h following PH (Figure 2). Before PH, OG livers exhibited increased cytoplasmic cyclin B1 immunoreactivity compared with both YC and OC livers. Quantitative digital image analysis revealed cytoplasmic cyclin B1 positivity in approximately 36.4% of hepatocytes in OG livers, compared with 10.8% and 12.0% in OC and YC livers, respectively. GABA pretreatment also increased nuclear cyclin D1 immunoreactivity relative to OC livers, whereas nuclear cyclin A and pHH3 immunoreactivity remained comparatively low (Figure 2A & C). These observations suggest that GABA pretreatment promotes the accumulation of selected cell-cycle regulatory proteins before PH, without inducing a correspondingly pronounced mitotic response.

**Figure 2.**
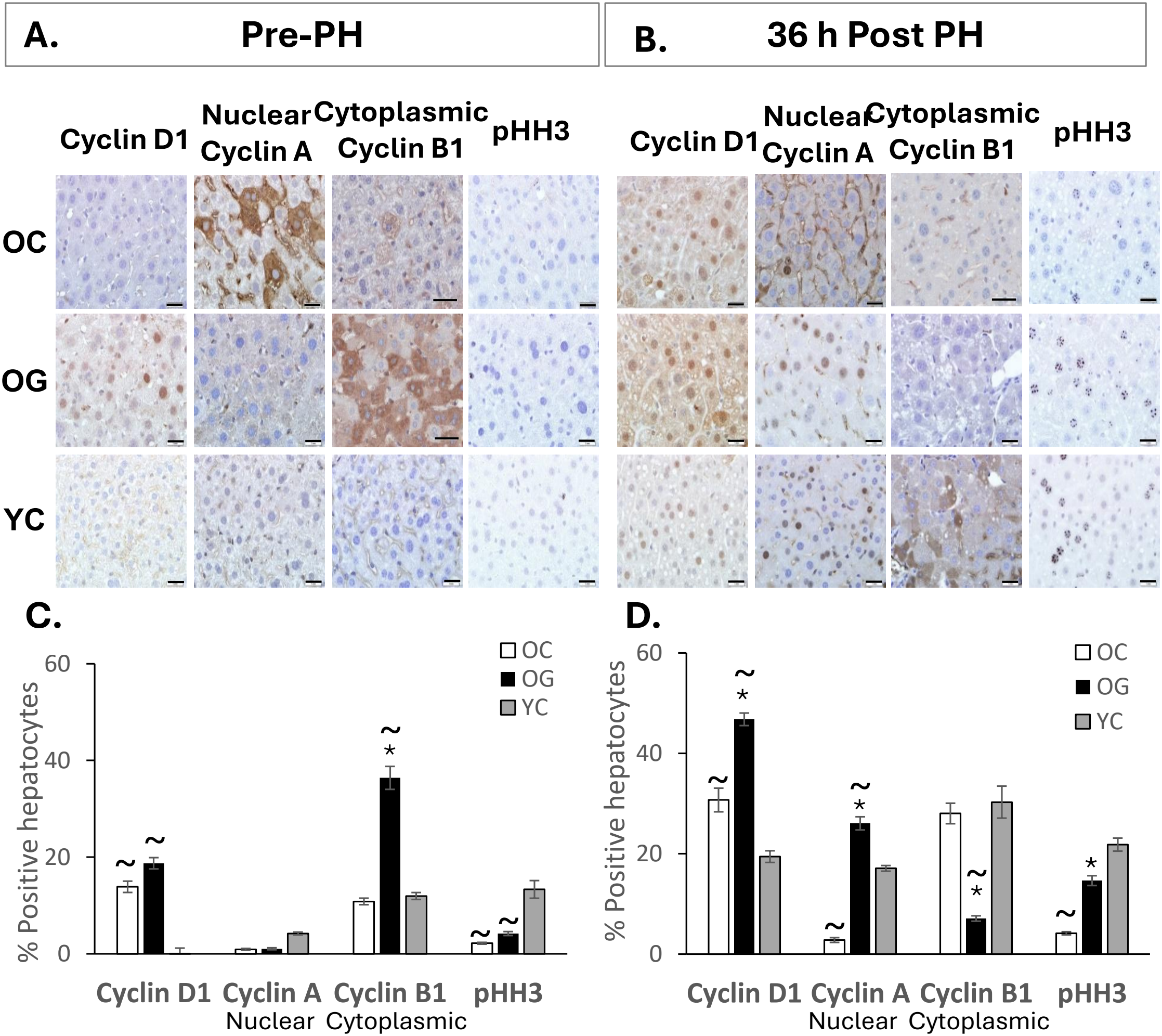
GABA pretreatment alters hepatocellular cell-cycle-associated activity before and after partial hepatectomy. A. & **B.** Representative immunohistochemical images of cyclin D1, nuclear cyclin A, cytoplasmic cyclin B1, and phosphorylated histone H3 (pHH3) in liver sections obtained from aged control (OC), GABA-pretreated aged (OG), and young control (YC) mice before PH (**A**.) and at 36 h following PH (**B.)**Original magnification, ×600; scale bars, 40 µm. (**C. & D.**) Quantification of cell-cycle-associated protein immunoreactivity before PH (**C.**) and at 36 h following PH (**D.**) using Aperio digital slide scanning and whole-slide image analysis. Nuclear immunoreactivity was quantified for cyclins D1 and A and pHH3, whereas cytoplasmic immunoreactivity was quantified for cyclin B1. Before PH, OG livers exhibited pronounced accumulation of cytoplasmic cyclin B1 relative to OC and YC livers. Following PH, cytoplasmic cyclin B1 immunoreactivity decreased in OG hepatocytes, accompanied by increased nuclear cyclin A and pHH3 immunoreactivity. These findings are consistent with an altered cell-cycle-associated state before PH and enhanced cell-cycle progression following regenerative stimulation. Data are presented as mean ± SEM (n = 6-8 mice/group). *P < 0.05 versus OC; ∼P < 0.05 versus YC.

Following PH, distinct changes in cell-cycle-associated protein expression were observed in OG livers. At 36 h post-PH, cytoplasmic cyclin B1 positivity decreased from 36.4% to 7.1% in OG livers, whereas it increased from 10.8% to 28.0% in OC livers. This reduction in cytoplasmic cyclin B1 expression in OG livers was accompanied by marked increases in nuclear cyclin A and pHH3 immunoreactivity. Nuclear cyclin A positivity increased from approximately 1.0% before PH to 26.0% following PH in OG livers, compared with an increase from 0.9% to 2.8% in OC livers. Similarly, post-PH pHH3 positivity reached 14.6% in OG livers compared with 4.1% in OC livers (Figure 2B & D). These differential patterns are consistent with GABA-pretreated aged hepatocytes mounting a more advanced cell-cycle-associated response following PH.

Additional evidence of GABA-induced cellular changes before PH was obtained through quantitative nuclear morphometric analysis (Supplemental Figure S2). Before PH, OG hepatocytes exhibited and lower nuclear densities per field and large nuclear area than those observed in YC and OC livers. By Day 2 following PH, nuclear area increased in YC and OC livers but decreased in OG livers. Conversely, nuclear density decreased in YC and OC livers but increased markedly in OG livers per field field of view (Supplemental Figure S2a,). This reciprocal pattern indicates that GABA-pretreated aged livers undergo distinct morphological changes during the early regenerative period.

To further investigate whether preparatory DNA synthesis occurred during GABA pretreatment, BrdU incorporation was examined in liver tissues from mice receiving BrdU in drinking water throughout the seven-day pretreatment period, without subsequent PH. Increased nuclear BrdU immunoreactivity in OG livers relative to aged controls was consistent with DNA synthesis occurring before the regenerative stimulus (Supplemental Figure S3). Collectively, these observations support a model in which GABA pretreatment primes aged hepatocytes before regenerative demand arises, potentially reducing the extent of preparatory cell-cycle progression required following hepatic resection.

### GABA-Induced Enhancement of Regenerative Competence Persists Following Hepatocyte Isolation

Next, to determine whether the cellular changes induced by GABA pretreatment persisted following removal of hepatocytes from their hepatic microenvironment, primary hepatocytes were isolated from YC, OC, and OG mice and maintained in culture without additional GABA administration. Growth-associated activity was assessed over a 48 h culture period using viability assays (Figure 3A). Hepatocytes isolated from YC mice exhibited a progressive increase in adherent cellular biomass, whereas OC hepatocytes exhibited a substantially attenuated response. In contrast, OG hepatocytes exhibited enhanced growth-associated activity relative to OC hepatocytes. At 48 h following isolation, relative adherent cellular biomass increased approximately 4.6-fold in YC hepatocytes, compared with 1.6-fold in OC and 3.5-fold in OG hepatocytes, relative to the initial 2 h measurements (Figure 3A). These findings suggest that the effects of GABA pretreatment on hepatocyte regenerative competence persist following isolation and withdrawal of GABA.

**Figure 3.**
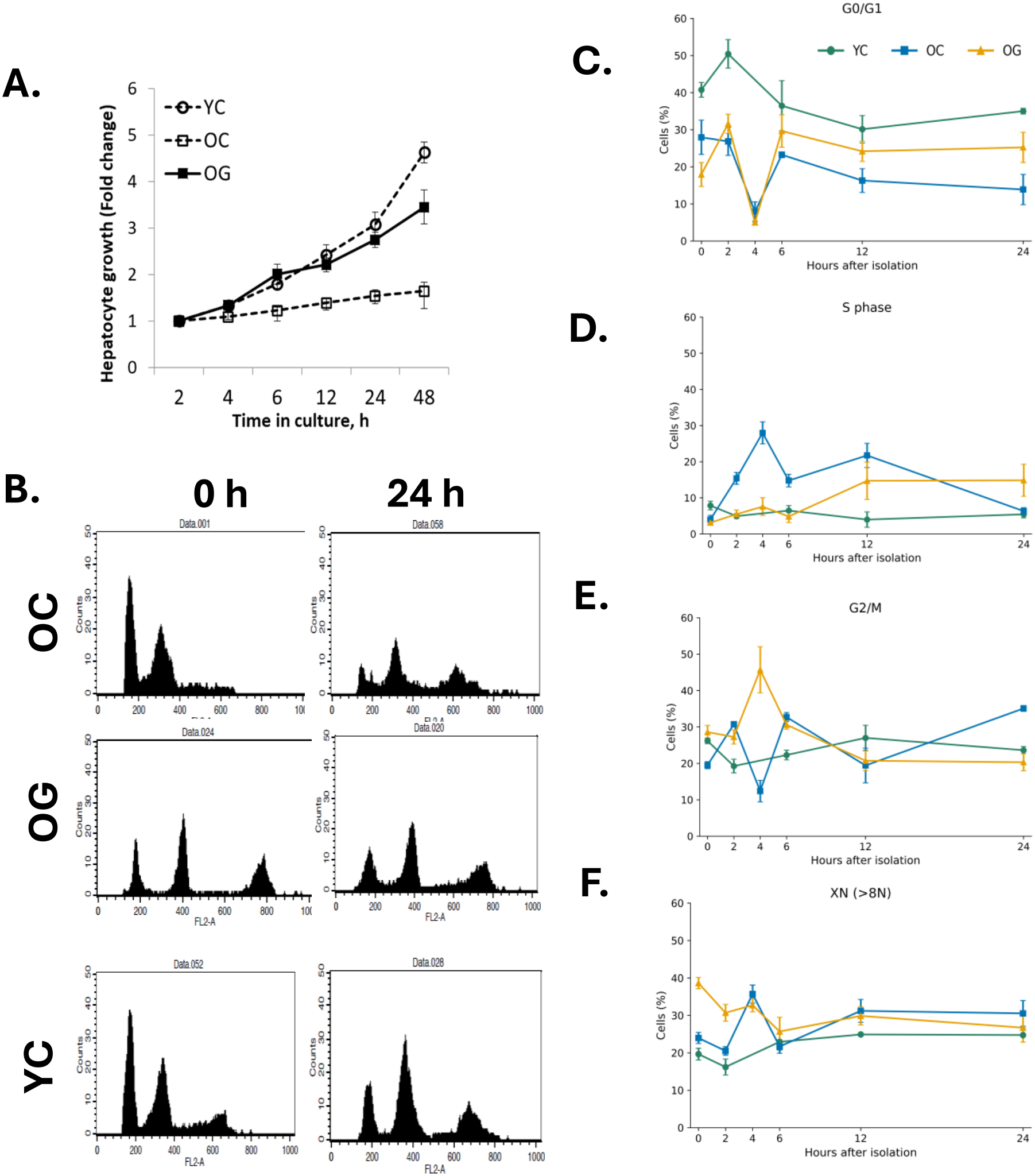
GABA pretreatment alters DNA-content distribution and growth-associated activity in isolated aged hepatocytes. **A.** Growth-associated activity of primary hepatocytes isolated from young control (YC), aged control (OC), and GABA-pretreated aged (OG) mice and maintained in culture without additional GABA exposure. Relative adherent cellular biomass was assessed using the crystal violet assay over 48 h and expressed as fold change relative to the initial 2 h measurement. **B.** Representative flow cytometric DNA-content histograms of propidium iodide-stained hepatocytes immediately following isolation (0 h) and after 24 h in primary culture. **C.-F.** Change in the relative proportions of hepatocytes within the G0/G1-associated (**C.**), S-phase-associated (**D.**), G2/M-associated (**E.**), and higher-DNA-content (XN; >8N) (**F.**) populations at 0, 2, 4, 6, 12, and 24 h following isolation. Data are presented as mean ± SEM. DNA-content data were compiled from independent experimental series, with biological replicate numbers varying by group and time point (n=3-6/group). Extended DNA-content profiles are presented in Supplemental Figure S4.

To investigate whether this enhanced growth-associated response was accompanied by alterations in cell-cycle-associated status, cellular DNA-content distributions were examined immediately following hepatocyte isolation and at designated timepoints during primary culture using propidium iodide staining and flow cytometry (Figure 3B–F). Representative DNA-content histograms revealed differences among YC, OC, and OG hepatocytes both at isolation and during subsequent culture.

At the time of isolation, OG hepatocytes exhibited greater representation of the G2/M-associated and higher-DNA-content (XN) populations than OC hepatocytes, accompanied by a reduced proportion of cells within the G0/G1-associated population (Figure 3B). These observations were consistent with the increased nuclear area, BrdU incorporation, and accumulation of cytoplasmic cyclin B1 observed in OG livers before PH (Figure 2 and Supplemental Figures S2 and S3).

Analysis of DNA-content distributions over time revealed particularly pronounced differences between OC and OG hepatocytes during the early culture period. At 2 h following isolation, the S-associated population increased to approximately 15.4% in OC hepatocytes, compared with 5.5% and 4.9% in OG and YC hepatocytes, respectively. By 4 h, the S-associated population constituted approximately 28.0% of OC hepatocytes but only 7.6% of OG hepatocytes (Figure 3D). Conversely, the G2/M-associated population constituted approximately 45.7% of OG hepatocytes compared with 12.4% of OC hepatocytes (Figure 3E). These contrasting DNA-content distributions suggest that untreated aged hepatocytes undergo more extensive preparatory DNA synthesis during the early culture period, whereas GABA-pretreated aged hepatocytes exhibit a DNA-content profile consistent with a more advanced state of cell-cycle-associated progression.

During subsequent culture, the G2/M-associated population in OG hepatocytes declined, while the G0/G1-associated population increased relative to its initial representation. In contrast, OC hepatocytes exhibited greater G2/M-associated representation at 24 h, consistent with a delayed cell-cycle-associated response. YC hepatocytes maintained a comparatively low representation of the S-associated population during the early culture period, although their overall DNA-content distributions remained distinct from those of OG hepatocytes (Figure 3C-F). Extended DNA-content profiles, including additional saline- and AABA-treated control groups, are presented in Supplemental Figure S5.

Given the physiological polyploidy of hepatocytes, DNA-content distributions alone cannot unequivocally distinguish conventional cell-cycle progression from changes involving different ploidy states. Nevertheless, when considered alongside the pre-PH accumulation of cytoplasmic cyclin B1, BrdU incorporation, and subsequent mitosis-associated responses *in vivo*, the temporal differences between OC and OG hepatocytes support the hypothesis that GABA pretreatment establishes a state of enhanced regenerative competence before exposure to a proliferative stimulus. The persistence of these differences following hepatocyte isolation further suggests that the enhanced regenerative responsiveness is at least partly attributable to changes within the hepatocytes themselves.

### GABA Pretreatment Modifies the Temporal Expression of Cell-Cycle Regulatory Proteins in Isolated Hepatocytes

To further characterize the molecular changes underlying the distinct DNA-content distributions observed in OC and OG hepatocytes, we examined the expression and temporal profiles of cell-cycle-associated proteins, including cyclin D1, cyclin A, cyclin B1, and phosphorylated histone H3 (pHH3), in isolated primary hepatocytes (Figure 4). Immunofluorescence analysis revealed differences in cyclin expression between hepatocytes isolated from OC and OG mice (Figure 4A). To further characterize these differences, Western blot analysis was performed on protein extracts obtained from YC, OC, and OG hepatocytes immediately following isolation (0 h) and after 24 h in culture (Figure 4B). Freshly isolated OC hepatocytes exhibited relatively low expression of cell-cycle-associated proteins. In contrast, OG hepatocytes exhibited markedly greater expression of cyclins A and B1 at the time of isolation, consistent with the altered initial DNA-content distributions observed in Figure 3. Following 24 h in culture, OG and YC hepatocytes exhibited increased expression of pHH3, whereas OC hepatocytes predominantly expressed cyclins D1 and A, with comparatively low expression of cyclin B1 and pHH3.

**Figure 4.**
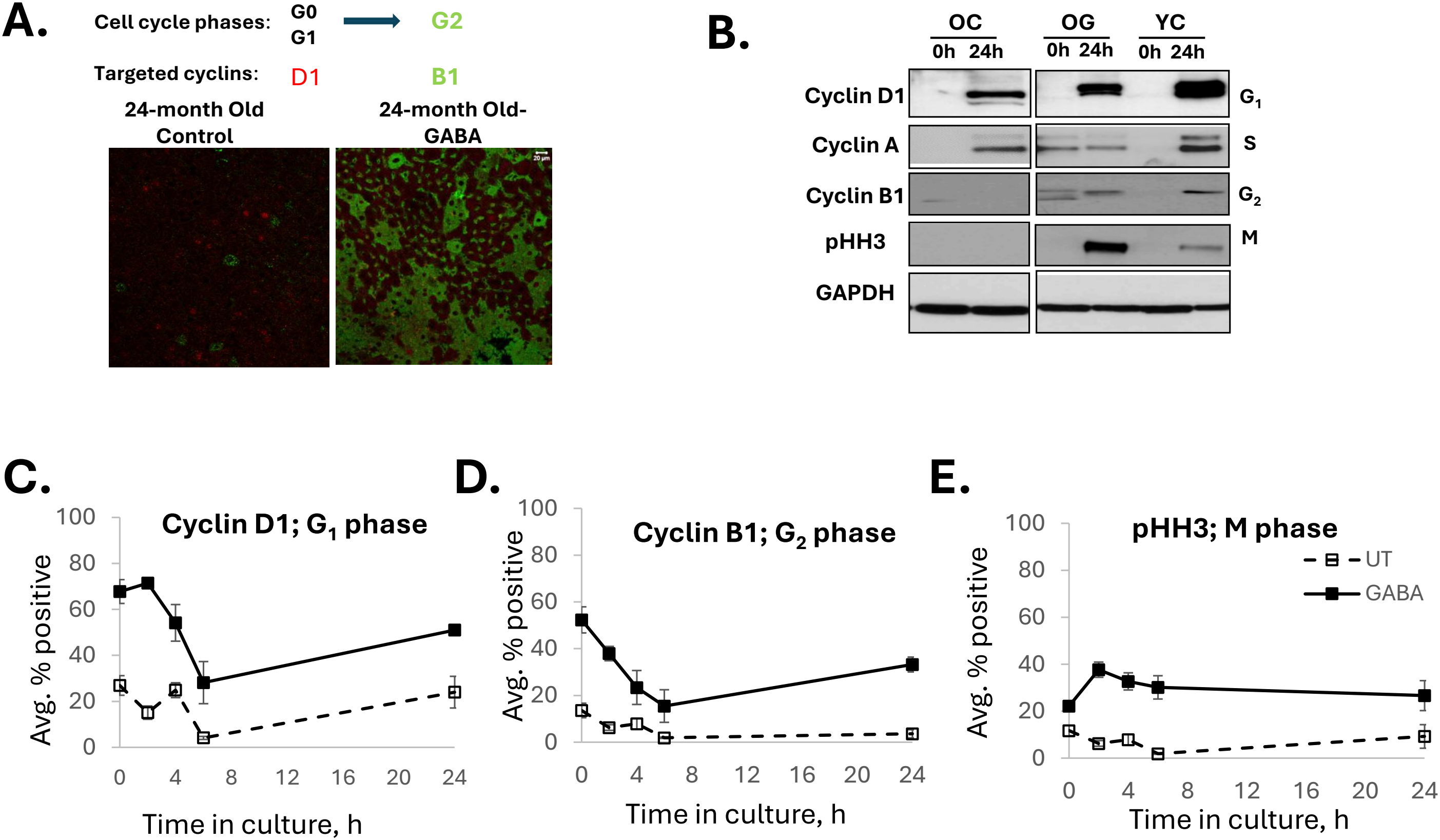
GABA pretreatment modifies the temporal expression of cell-cycle regulatory proteins in isolated aged hepatocytes. **A.** Representative Western blot analysis of cyclins D1, A, and B1 and phosphorylated histone H3 (pHH3) in primary hepatocytes isolated from aged control (OC), GABA-pretreated aged (OG), and young control (YC) mice at the time of isolation (0 h) and after 24 h in culture. GAPDH served as the loading control. Freshly isolated OG hepatocytes exhibited increased expression of cyclins A and B1, followed by increased pHH3 expression after 24 h in culture. **B.** Representative immunofluorescence images illustrating differential expression of cyclin D1 (red) and cyclin B1 (green) in hepatocytes from OC and OG mice. Increased cyclin B1 immunoreactivity in OG hepatocytes provides complementary evidence of GABA-associated alterations in cell-cycle regulatory protein expression. C.-E. Altered percentages of hepatocytes over time positive for cyclin D1 (**C.**), cyclin B1 (**D.**), and pHH3 (E)., determined by multiparameter flow cytometric analysis at 0, 2, 4, 6, and 24 h following isolation. Hepatocytes obtained from OC and OG mice were maintained in culture without further GABA exposure. Data are presented as mean ± SEM. Experiments were performed twice using three independent animals per group per experiment (total n = 6 mice/group).

Extended Western blot analyses, including hepatocytes isolated from saline- and AABA-treated aged mice, further illustrated these differences (Supplemental Figure S4). Densitometric analysis of immunoblots revealed pronounced cyclin B1 expression in freshly isolated OG hepatocytes and increased pHH3 expression following 24 h in culture (Supplemental Figure 4). These changes were less apparent in the corresponding aged control groups. Temporal analysis of cell-cycle-associated proteins further revealed differences in the expression of cyclins D1, A, and B1, CDK1/2, E2F, and pHH3 between OC and OG hepatocytes during the 24 h culture period (Supplemental Figure S5).

To examine the temporal expression of individual cell-cycle-associated proteins at the cellular population level, isolated hepatocytes were subjected to triple immunofluorescent staining and flow cytometric analysis at 0, 2, 4, 6, and 24 h following isolation (Figure 4C–E). OG hepatocytes exhibited greater representation of cyclin D1-, cyclin B1-, and pHH3-positive populations than OC hepatocytes throughout the culture period. Cyclin B1 positivity was particularly pronounced in freshly isolated OG hepatocytes and declined during the first 6 h in culture. In contrast, pHH3 positivity increased during the early culture period and remained elevated at 24 h (Figure C-E). These temporal expression patterns are consistent with the Western blot observations and suggest that GABA pretreatment alters the cell-cycle-associated state of aged hepatocytes before isolation and their subsequent response to culture conditions.

To further investigate the relationship between GABA-induced hepatocyte priming before PH and the subsequent regenerative response, we examined cell-cycle-associated protein expression, hepatic DNA content, and mitotic activity in liver specimens obtained before and following PH (Supplemental Figure S6). Prior to PH, OG livers exhibited significantly greater cyclin B1 immunoreactivity than OC livers (approximately 36% vs. 11%). This was accompanied by increased pHH3 immunoreactivity at 36 h following PH (approximately 15% vs. 4%), consistent with enhanced mitotic activity in GABA-pretreated aged livers (Supplemental Figure S6 B&C). Hepatic DNA content per unit tissue mass was also higher in OG than in OC livers before PH, whereas DNA content was comparable between the two groups at 36 h following PH (Supplemental Figure S6D). Furthermore, at 48 h following PH, the mitotic index in OG livers was approximately fourfold higher than that in OC livers and approached that observed in YC livers (Supplemental Figure S6E). Collectively, these findings provide additional evidence that GABA pretreatment promotes cellular changes before PH, potentially reducing the requirement for subsequent DNA synthesis and facilitating earlier progression into mitosis in response to regenerative stimulation.

To further examine the functional consequences of GABA-mediated priming, isolated hepatocytes were challenged with paclitaxel, a microtubule-stabilizing agent that disrupts normal mitotic progression. OC hepatocytes exhibited a relatively limited increase in the sub-G1 DNA-content population following paclitaxel exposure. In contrast, OG hepatocytes exhibited a pronounced increase in sub-G1 events by 12 h, which became more evident at 24 h (Supplemental Figure S7). Comparisons of paclitaxel-treated and untreated cultures indicated that GABA pretreatment enhanced the susceptibility of aged hepatocytes to mitotic disruption. These observations were consistent with the greater representation of G2/M-associated DNA-content populations and increased expression of mitosis-associated proteins observed in OG hepatocytes.

Collectively, the differential expression of cyclins A and B1 at isolation, the subsequent increase in pHH3 expression, and enhanced susceptibility to paclitaxel support the hypothesis that GABA pretreatment establishes a distinct cell-cycle-associated state in aged hepatocytes. Rather than initiating the entire preparatory response following exposure to a proliferative stimulus, GABA-pretreated hepatocytes may enter the regenerative period with selected molecular components required for subsequent cell-cycle progression already present.

### GABA Pretreatment Modifies Cell-Cycle-Associated Transcriptional Responses in Aged Livers

To gain insight into the molecular mechanisms underlying GABA-mediated hepatocyte priming, we examined gene-expression profiles in YC, OC, and OG livers before and after PH using Affymetrix microarray analysis. Hierarchical clustering of 851 expressed probe sets associated with cell-cycle regulation revealed distinct transcriptional profiles before and after PH, with comparatively less pronounced differences among age and treatment groups within each collection period (Supplemental Figure S8). These observations suggested that the enhanced regenerative response following GABA pretreatment may involve selective transcriptional changes within specific cell-cycle regulatory pathways rather than widespread alterations across all cell-cycle-associated genes.

Given the accumulation of cytoplasmic cyclin B1 before PH, the distinct DNA-content distributions of isolated OG hepatocytes, and their increased susceptibility to mitotic disruption, we focused on transcriptional changes associated with the G2/M transition. Hierarchical clustering of 150 differentially expressed G2/M-associated entries revealed distinct expression patterns among the experimental groups (Figure 5A). Before PH, OC and OG livers exhibited relatively similar expression profiles that were distinct from those of YC livers. Following PH, however, the transcriptional profiles of OC and OG livers diverged, with OG livers exhibiting an intermediate expression profile between OC and YC livers. Several G2/M-associated genes expressed in young regenerating livers exhibited similar expression patterns in OG livers. These findings suggest that GABA pretreatment partially restores selected components of the transcriptional response associated with liver regeneration in young mice.

**Figure 5.**
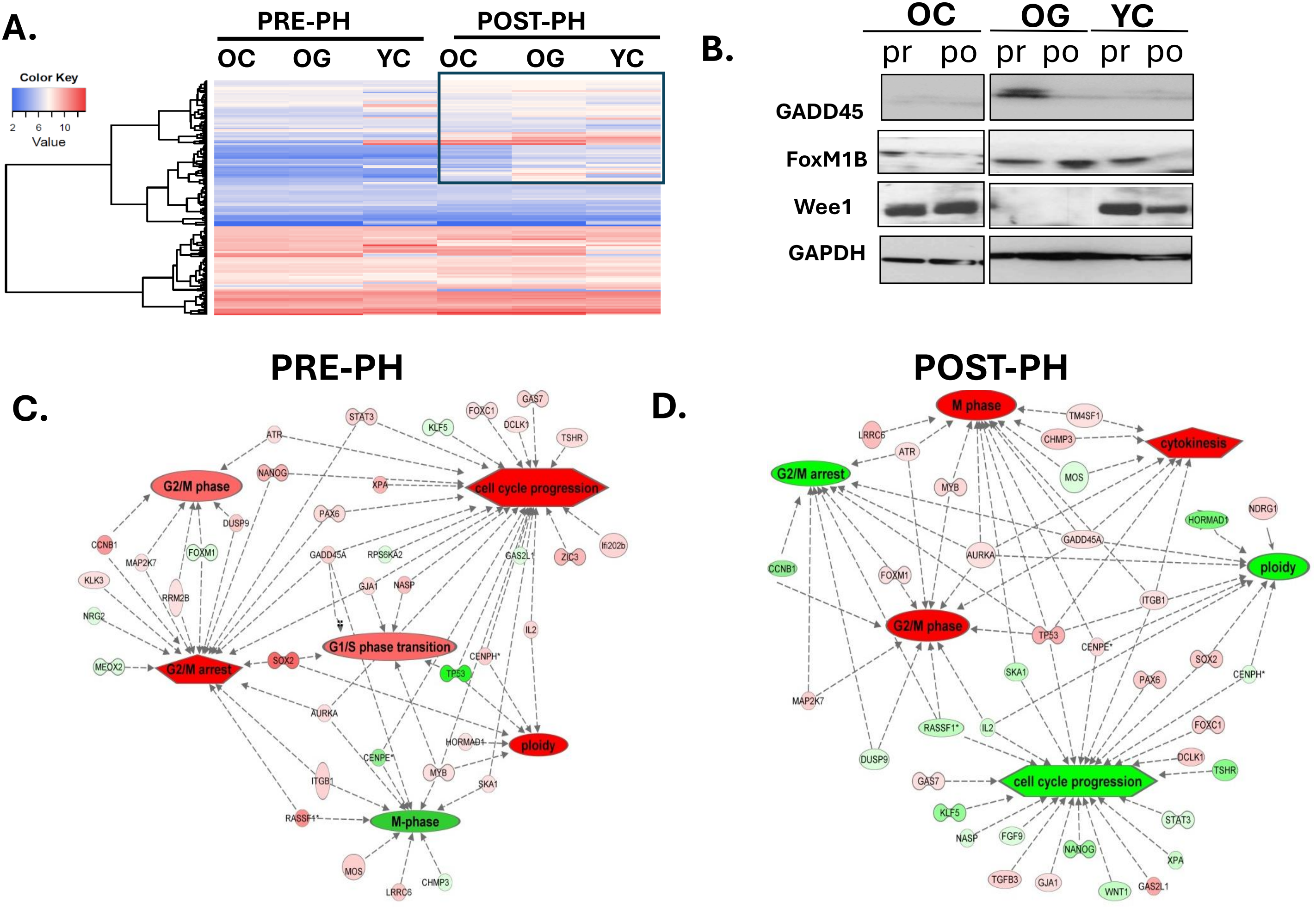
GABA pretreatment modifies cell-cycle-associated transcriptional responses in aged livers. (**A.**) Hierarchical clustering of 150 selected differentially expressed G2/M-associated gene-expression entries in liver specimens obtained from aged control (OC), GABA-pretreated aged (OG), and young control (YC) mice before and following PH. Relative expression levels are represented by a color gradient, with blue indicating lower expression and red indicating higher expression. (**B.**) Representative Western blot analysis of selected cell-cycle and growth-regulatory proteins, including GADD45, FoxM1B, TGF-β3, and Wee1, in whole-liver protein extracts obtained before PH (pr) and on Day 2 following PH (po). GAPDH served as the loading control. (**C–D**) Ingenuity Pathway Analysis (IPA) of differentially expressed genes exhibiting at least a twofold difference in expression between OG and OC livers before PH (**C**.) and following PH (**D**.). Red and green nodes represent increased and decreased expression or associated pathway predictions, respectively, according to the IPA network annotation.

To examine whether the transcriptional alterations were accompanied by changes at the protein level, Western blot analysis of whole-liver protein extracts obtained before and after PH was performed for selected regulatory proteins, including GADD45, FoxM1B, Wee1, and TGF-β3 (Figure 5B). These proteins were selected based on their association with cell-cycle checkpoint regulation, mitotic progression, and growth-regulatory signaling. Differential protein-expression patterns were observed among YC, OC, and OG livers before and after PH, providing complementary protein-level evidence of alterations in cell-cycle-associated regulatory mechanisms following GABA pretreatment.

To further characterize the biological processes associated with these transcriptional changes, Ingenuity Pathway Analysis (IPA) was performed using genes exhibiting at least a twofold difference in expression between OG and OC livers before and after PH (Figure 5C and D). Before PH, GABA pretreatment was associated with differential expression of genes involved in cell-cycle progression, G1-phase progression, transition into G2, regulation of ploidy, and G2/M checkpoint-associated processes. In contrast, expression patterns associated with mitotic progression were comparatively less pronounced (Figure 5C). These transcriptional changes were consistent with the accumulation of selected cell-cycle regulatory proteins observed in OG livers before PH.

Following PH, OG livers exhibited a distinct transcriptional response characterized by increased expression of genes associated with mitotic progression and cytokinesis relative to OC livers (Figure 5D). Complementary functional enrichment analysis further identified cell-cycle-associated pathways among the differentially expressed genes in regenerating OG and OC livers (Supplemental Figure S8). Selected differentially expressed genes and their associated expression changes are presented in Supplemental Table S2.

Collectively, these findings suggest that GABA pretreatment modifies selected transcriptional and protein-expression programs associated with cell-cycle regulation in aged livers. The association of GABA pretreatment with G2/M checkpoint-related transcriptional changes before PH, followed by increased representation of mitosis- and cytokinesis-associated transcriptional programs after PH, supports a model in which aged hepatocytes undergo preparatory cellular changes before regenerative demand arises. Following PH, this altered initial cellular state may facilitate a more effective transition into the proliferative and mitotic phases of liver regeneration.

## Discussion

Restoration of hepatic regenerative capacity in older individuals remains a significant challenge, particularly in the context of hepatic resection and liver transplantation. Age-associated alterations in cell-cycle regulation, cellular senescence, metabolic homeostasis, and intercellular signaling contribute to diminished hepatic regenerative responsiveness [5, 33, 34]. Although aged hepatocytes retain the capacity to proliferate, their ability to initiate and coordinate an effective regenerative response is compromised. In the present study, transient administration of γ-aminobutyric acid (GABA) before partial hepatectomy (PH) enhanced hepatocellular proliferative and mitotic activity and improved early liver mass recovery in aged mice. Our findings support a model in which GABA pretreatment establishes a state of enhanced regenerative competence before such demand arises, rather than stimulating proliferation exclusively following injury.

These findings build upon previous investigations from our group demonstrating the hepatoprotective effects of GABAergic modulation. Activation of GABA receptors before extended hepatectomy or liver transplantation attenuated oxidative stress, hepatocellular apoptosis, and graft injury through alterations in Akt and ATM/H2AX-associated signaling [46–48]. We subsequently demonstrated that preemptive GABA administration protects against severe liver injury through preservation of mitochondrial integrity, reduction of hepatocellular apoptosis and necrosis, and modulation of JAK2/STAT3-associated survival signaling [23]. While these investigations primarily addressed hepatocellular survival, the present study identifies an additional potential role for GABA in enhancing hepatocellular proliferative competence.

A central observation was the accumulation of cytoplasmic cyclin B1 in GABA-pretreated aged (OG) hepatocytes before PH, accompanied by increased nuclear area, reduced nuclear density, and increased BrdU incorporation. As cyclin B1 and its association with CDK1 are essential components of the molecular machinery governing mitotic entry [35, 36], these findings are consistent with the acquisition of a premitotic cellular state. Following PH, decreased cytoplasmic cyclin B1 in OG livers was accompanied by increased nuclear cyclin A, Ki67, and pHH3 immunoreactivity. These observations suggest that a proportion of OG hepatocytes had initiated preparatory cell-cycle-associated processes before PH, potentially reducing the extent of subsequent progression required to mount an effective regenerative response.

Similarly, the reciprocal changes in hepatocyte nuclear morphology further support this interpretation. Before PH, OG hepatocytes exhibited enlarged nuclei and reduced nuclear density relative to young control (YC) and aged control (OC) hepatocytes. Following PH, nuclear area decreased while nuclear density increased in OG livers, whereas the opposite occurred in YC and OC livers. GABAergic signaling has previously been implicated in regulation of cellular volume, growth factor responsiveness, and cell-cycle activation [16, 17]. Nuclear enlargement in OG hepatocytes may therefore reflect increased biosynthetic activity, DNA synthesis, or altered ploidy. Although subsequent morphological changes are compatible with cellular division, nuclear morphology cannot independently establish completed proliferation, and liver mass recovery reflects contributions from both hypertrophy and hyperplasia [2, 33]. Nevertheless, these findings, together with increased BrdU incorporation and mitotic activity, support an altered regenerative response following GABA pretreatment.

The persistence of GABA-associated changes following hepatocyte isolation suggests that the primed cellular state is retained, at least transiently, outside the intact hepatic environment. In the absence of further GABA exposure, OG hepatocytes exhibited enhanced growth-associated activity, distinct DNA-content distributions, and altered cell-cycle regulatory protein expression. For example, during early culture, OC hepatocytes exhibited increased representation of the S-phase-associated population, whereas OG hepatocytes demonstrated greater representation of the G2/M-associated population. These temporal differences suggest that untreated aged hepatocytes require additional preparatory cell-cycle progression that may have already been initiated in OG hepatocytes during pretreatment. Importantly, GABA-mediated priming does not necessarily reproduce the proliferative behavior of YC hepatocytes but may provide an alternative means of enhancing regenerative competence.

Interpretation of these findings must account for physiological hepatocyte polyploidy. The mammalian liver contains heterogeneous populations of diploid, tetraploid, octaploid, and higher-ploidy hepatocytes, whose relative abundance changes during development, aging, and regeneration [37, 38]. Consequently, DNA-content distributions cannot unequivocally distinguish conventional cell-cycle progression from alterations in ploidy. However, increased cyclin A and B1 expression in freshly isolated OG hepatocytes, followed by increased pHH3 expression during culture, provides complementary evidence of altered proliferative competence. Furthermore, OG hepatocytes exhibited greater susceptibility to paclitaxel-mediated cytotoxicity than OC hepatocytes, consistent with increased engagement of cell-cycle-associated processes. Although paclitaxel sensitivity does not establish G2-specific cell death, these observations support the proposed priming model. Application of fluorescence ubiquitination-based cell-cycle indicator (FUCCI) technology, previously employed by our group to visualize hepatocellular cell-cycle progression following PH [49], combined with nucleotide pulse-chase labeling and ploidy-specific analyses, would enable more direct characterization of GABA-mediated priming.

The timing and cellular context of GABA exposure may be critical determinants of its regenerative effects. GABA receptor activation regulates proliferation through H2AX-associated checkpoint signaling in embryonic and neural crest stem cells [16], whereas GABA promotes cellular swelling and cell-cycle recruitment in neonatal neural precursors under appropriate growth factor conditions [17]. GABAergic signaling also influences neural stem cell quiescence and pancreatic β-cell proliferation [18, 19]. Earlier investigations demonstrated that continued GABA exposure impaired liver mass recovery following PH in rats [24, 25]. Accordingly, GABA administration was discontinued following PH in the present study. Exploratory experiments involving continued GABA exposure after hepatocyte isolation revealed different cyclin B1 expression dynamics in OC and OG hepatocytes, suggesting that cellular responsiveness to GABA may depend on their initial proliferative state. These observations are consistent with our previous findings that the protective effects of GABAergic modulation during liver transplantation depend on graft pretreatment conditions [47]. Collectively, the evidence suggests that GABA may facilitate proliferative preparation while modulating subsequent checkpoint progression. Whether GABA withdrawal is necessary for enhanced mitotic progression remains to be established.

At the transcriptional level, GABA pretreatment selectively modified cell-cycle regulatory programs rather than comprehensively restoring the youthful hepatic transcriptome. Although pre-PH expression profiles remained relatively similar between OC and OG livers, greater divergence emerged following PH, with selected G2/M-associated expression patterns in OG livers resembling those of YC livers. Pathway analyses identified alterations in DNA replication, ploidy, and checkpoint-associated processes before PH, followed by enrichment of mitosis- and cytokinesis-associated transcriptional programs after PH. Protein-expression analyses of GADD45, FoxM1B, Wee1, and TGF-β3 identified additional candidate regulatory pathways. Previous studies demonstrating that FoxM1B expression and growth hormone administration enhance regenerative activity in aged mice [9, 10] provide a potential link between GABA-mediated priming and established mechanisms of age-associated regenerative impairment. These findings suggest that GABA may establish a permissive cellular state that modifies the timing and coordination of subsequent regenerative gene expression.

The concept of restoring regenerative competence through selective modification of cellular states is increasingly supported by studies of hepatic plasticity. Stimulation of proliferation in aged livers can restore selected youthful gene-expression patterns, and liver regeneration involves dynamic transcriptional reprogramming [39, 40]. Single-cell studies have identified heterogeneous hepatocyte populations that adopt developmental and proliferation-associated programs while others maintain differentiated metabolic functions [3, 42]. PH also induces transient DNA methylation changes that partially recapitulate developmental epigenetic programs [43]. More recent investigations have demonstrated that restoration of NAT10-mediated RNA acetylation and PARP10 signaling [13], hepassocin-associated AMPK activation [14], and young B-cell-derived lymphotoxin-β signaling [15] can improve regenerative responsiveness in aged livers. Together, these studies reinforce the concept that age-associated regenerative impairment represents a modifiable biological state. Future investigations should elucidate the mechanism of action and pathways involved in GABA-mediated priming. Our previous findings implicating JAK2/STAT3, Akt, and ATM/H2AX signaling in GABA-mediated hepatoprotection identify particularly relevant candidate pathways [23, 46–48].

The contribution of the hepatic microenvironment to GABA-mediated regeneration also warrants investigation. Hepatic stellate cells, sinusoidal endothelial cells, Kupffer cells, and other immune cell populations regulate regeneration through paracrine signaling, extracellular matrix remodeling, and inflammatory responses [3, 4, 33, 44, 45]. Aging disrupts these interactions through changes in cellular composition, senescence, and metabolic and inflammatory signaling [12, 34]. Recent findings highlighting metabolic communication between hepatocytes and macrophages further emphasize the importance of these interactions [4]. Our previous observations that GABAergic modulation attenuates ischemia/reperfusion injury and preserves sinusoidal endothelial integrity suggest that its effects may extend beyond hepatocyte-intrinsic mechanisms [47, 48, 50]. Although GABA-associated differences persisted following hepatocyte isolation, contributions from nonparenchymal cells and systemic factors during pretreatment cannot be excluded. Cell-type-specific and spatial analyses will help identify the cellular targets responsible for these effects.

Pharmacological preparation of hepatocytes before anticipated regenerative demand has particular relevance to elective hepatic resection and liver transplantation. Our previous preliminary investigation using human liver monosegments subjected to oxygenated machine perfusion demonstrated increased Ki67 immunoreactivity, reduced TUNEL immunoreactivity, preservation of sinusoidal endothelial architecture, and reduced CDKN1A/p21 expression following GABA pretreatment [50]. Although limited to tissue from a single nonaged donor, these observations provide preliminary evidence that GABA-mediated modulation of hepatocellular physiology may extend beyond rodent models. Controlled pharmacological priming during donor liver preparation or machine perfusion could potentially improve the utilization of aged or otherwise marginal liver grafts. Further investigation is required to establish the molecular mechanisms, optimal treatment conditions, and safety of GABA-mediated priming in clinically relevant models.

Taken together, our findings support a model in which transient GABA pretreatment enhances regenerative competence in aged hepatocytes through preparatory changes in DNA synthesis-associated activity, nuclear morphology, cell-cycle regulatory protein expression, and selected transcriptional programs. These changes may facilitate subsequent mitotic progression and early liver mass recovery following PH. Rather than requiring comprehensive reversal of cellular aging, GABA-mediated priming may selectively modify processes that limit regenerative responsiveness, providing a foundation for developing strategies to enhance the regenerative reserve of aged livers and potentially expand the donor pool for liver transplantation.

## Author Contributions

The study was conceptualized by JHN. Data were curated by FKR, TH, LK, LJL-T, KRJ-W, and BHE. Formal analysis was performed by JHN, FKR, LJL-T, and LK. Funding was acquired by JHN and JLK. The investigation was performed by JHN, FKR, TH, LJL-T, and LK. The methodology was developed by FKR, TH, KRJ-W, LJL-T, LK, BHE, and LP. The project administrators were JHN, FKR, and LK. Resources were obtained by JHN and LP. Software was provided/handled by DS, XW, YM, YA and EAT. Validation was performed by JHN, FKR, LJL-T, and LK. Figures and tables were gathered/created by FKR, LJL-T, and LK. The manuscript was written by JHN, FKR, LJL-T, and LK. Critical review was performed by JHN, FKR, JLK, and TT.

## Data availability statement

The datasets generated and/or analyzed during the current study are available from the corresponding author; the microarray data are available in the EMBL-EBI ArrayExpress repository (Accession code: E-MTAB-2810). Data availability statement: The datasets generated and/or analyzed during the current study are available from the corresponding authors; the microarray data are available in the EMBL-EBI ArrayExpress repository (Accession code: E-MTAB-2810).

## Supplemental Figure Legends

**Supplemental Figure S1. Physiological and histological assessment of GABA pretreatment in aged mice.**

(**A.**) Changes in body weight following 7 days of treatment in young control (YC), aged control (OC), saline-treated aged (OS), α-aminobutyric acid-treated aged (OA), and GABA-treated aged (OG) mice. Data are presented as mean ± SEM (YC, n = 8; OC, n = 8; OS, n = 9; OA, n = 8; OG, n = 9). *P < 0.001 versus YC; n.s., not significant among aged treatment groups.

(**B.**) Representative hematoxylin and eosin (H&E)-stained liver sections obtained from the five experimental groups following the 7-day pretreatment period. No overt GABA-associated histopathological alterations were observed. Lower panels show higher-magnification images of the regions indicated in the upper panels. Scale bars, 500 µm (upper panels) and 200 µm (lower panels); n = 5 mice/group.

**Serum biochemical parameters are presented in Supplemental Table S1.**

**Supplemental Figure S2. GABA pretreatment alters hepatocyte nuclear morphology before and after partial hepatectomy**. (**A.**) Representative H&E-stained liver sections obtained from aged control (OC), GABA-pretreated aged (OG), and young control (YC) mice before PH and on Day 2 following PH. Original magnification, ×600; scale bars, 40 µm. (**B.**) Quantification of hepatocyte nuclear cross-sectional area (µm²) before and following PH using Aperio whole-slide digital image analysis. Before PH, OG hepatocytes exhibited larger nuclear cross-sectional areas than OC and YC hepatocytes. Following PH, nuclear area increased in OC and YC hepatocytes but decreased in OG hepatocytes. (**C**.) Quantification of hepatocyte nuclear density, expressed as the number of hepatocyte nuclei per mm² of analyzed liver tissue. OG livers exhibited reduced nuclear density before PH, followed by increased nuclear density on Day 2 following PH relative to untreated aged controls. Data are presented as mean ± SEM (n = 8 mice/group). *P < 0.05 versus pre-PH YC and OC; #P < 0.05 versus Day 2 YC, where indicated.

**Supplemental Figure S3. GABA pretreatment promotes hepatocellular BrdU incorporation before partial hepatectomy.** Representative immunohistochemical images of bromodeoxyuridine (BrdU) incorporation in liver sections obtained from young control (YC), aged control (OC), and GABA-pretreated aged (OG) mice. Mice received BrdU in drinking water (1 mg/mL) throughout the 7-day pretreatment period, and liver specimens were collected without subsequent PH. Nuclear BrdU immunoreactivity was detected by immunohistochemistry, and tissue sections were digitally scanned using an Aperio ScanScope XT slide scanner with a ×20 objective. (n = 5 mice/group). Quantification is presented in Figure 1F.

**Supplemental Figure 4: Hepatocytes from GABA-treated aged mice actively advance to G2 in culture. (A)** Whole cell extracts were generated from cultured primary hepatocytes from Old-Control (OC), Old-Saline (OS), Old-AABA (OA), Old-GABA (OG) and Young-control (YC) mice at the time of isolation (0h) and after 24 hours in culture. These were examined by western blot for cell cycle phase markers Cyclins D1 (G1 phase), A (S phase), and B1 (G2 phase) and pHH3 (M phase). (**B**) Immunoblot band intensities of samples as in (A) were quantitated using ImageJ software. Band intensity for each protein was normalized to the corresponding GAPDH band intensity and plotted as Relative Density. Pre-PH livers (white bars) of Old-GABA mice had marked up-regulation of Cyclin B1 (B1) compared to OA, OS and OC mice. At 24 h post-PH, OG livers demonstrated a distinct up-regulation of pHH3 activity (blue bars), suggesting successful mitosis that resembled pHH3 activity in YC livers. Error bars are SEM; n=8 per group.

**Supplemental Figure S5. Extended DNA-content profiles of isolated primary hepatocytes following GABA pretreatment.** (**A.**) Representative flow cytometric DNA-content histograms of propidium iodide-stained primary hepatocytes isolated from aged control (OC), saline-treated aged (OS), AABA-treated aged (OA), GABA-pretreated aged (OG), and young control (YC) mice at the time of isolation (0 h) and following 24 h in culture. (**B**.) Representative temporal DNA-content profiles of OC and OG hepatocytes at 0, 4, 8, 12, and 24 h following isolation. Hepatocytes were gated to exclude cellular aggregates and doublets. DNA-content distributions were analyzed to characterize G0/G1-associated, S-phase-associated, G2/M-associated, and higher-DNA-content populations. (**C.**) Representative Western blot analysis of cyclins D1, A, and B1, cyclin-dependent kinases 1/2 (CDK1/2), E2F, and phosphorylated histone H3 (pHH3) in primary hepatocytes isolated from aged control (OC) and GABA-pretreated aged (OG) mice.

**Supplemental Figure S6. GABA-mediated hepatocyte priming before partial hepatectomy is associated with enhanced subsequent mitotic activity in aged livers. (A)** Schematic representation of liver specimen collection before and following two-thirds partial hepatectomy (PH), illustrating the use of resected liver tissue for pre-PH analysis and the regenerating liver remnant for subsequent post-PH analysis. **(B)** Representative immunofluorescence images of cyclin B1 expression before PH and immunohistochemical images of phosphorylated histone H3 (pHH3) expression at 36 h following PH in young control (YC), aged control (OC), and GABA-pretreated aged (OG) mice. **(C)** Quantification of pre-PH cyclin B1 and post-PH pHH3 immunoreactivity. OG livers exhibited significantly greater cyclin B1 expression before PH and increased pHH3 immunoreactivity at 36 h following PH compared with OC livers. **(D)** DNA content, expressed relative to tissue mass (µg/mg), in OC and OG livers before and at 36 h following PH. DNA content was higher in OG livers before PH but was comparable between the two groups following PH. **(E)** Hepatocyte mitotic index at 48 h following PH. GABA pretreatment increased mitotic activity in aged livers to levels approaching those observed in young controls. Data are presented as mean ± SEM; *P < 0.05 versus OC, where indicated.

**Supplemental Figure S7. GABA pretreatment enhances hepatocyte susceptibility to paclitaxel-mediated mitotic disruption.** Primary hepatocytes isolated from young and aged mice with or without 7 days of GABA pretreatment were cultured in the presence or absence of paclitaxel (20 nM). Cellular DNA content was assessed by propidium iodide staining and flow cytometry. (**A–B**) Temporal changes in the sub-G1 population of hepatocytes isolated from young control (YC), saline-treated young (YS), AABA-treated young (YA), and GABA-pretreated young (YG) mice cultured without (A) or with (B) paclitaxel. (**C–D**) Temporal changes in the sub-G1 population of hepatocytes isolated from aged control (OC) and GABA-pretreated aged (OG) mice cultured without (C) or with (D) paclitaxel. In the absence of paclitaxel, sub-G1 populations remained comparatively low across all experimental groups. Following paclitaxel exposure, GABA-pretreated hepatocytes exhibited a pronounced time-dependent increase in the sub-G1 population, with the greatest response observed in OG hepatocytes. (**E–G**) Quantification of sub-G1 (**E**), G2/M-associated (**F**), and higher-DNA-content (XN; >8N) (**G**) populations in YC, YG, OC, and OG hepatocytes following 24 h of culture in the presence or absence of paclitaxel. The marked increase in the sub-G1 population of OG hepatocytes was accompanied by reduced representation of G2/M-associated and XN populations.

**Supplemental Figure S8. GABA induces resetting of selected genes in livers of aged mice.** Affymetrix microarray was used to assess gene expression profiles in OC, OG, and YC livers pre- and post-PH. Heatmap of all 851 expressed probes related to liver cell cycle pathway in all tested samples out of 19579 total expressed genes. While there is a distinct difference in the profiles of Pre vs. Post analysis no major differences appear within the various treatment or age groups **(A**) Heatmap of selected cell-cycle-associated Affymetrix probe sets in liver specimens obtained from aged control (OC), GABA-pretreated aged (OG), and young control (YC) mice following partial hepatectomy (PH). Columns represent individual biological samples, and rows represent individual gene-expression probe sets. The blue-to-red color gradient indicates lower-to-higher normalized expression levels. Several genes associated with mitotic progression, chromosome segregation, spindle organization, and cytokinesis exhibited increased expression in OG livers relative to OC livers, with expression patterns resembling those observed in YC livers. (**B**) Functional enrichment analysis of differentially expressed genes in OG versus OC livers following PH, performed using MetaCore. Differentially expressed probe sets (P < 0.05) were included regardless of the direction of expression change, with all expressed genes in the corresponding microarray comparison serving as the background population. Horizontal bars indicate the number of differentially expressed genes associated with each functional category. The predominant biological processes included cell-cycle regulation, M-phase progression, DNA repair, DNA replication, mitotic checkpoint regulation, DNA packaging, and RNA splicing.

## Supporting information

Detail methods

