## Supplemental table 1 for "GABA Pretreatment Enhances Liver Regeneration Following Partial Hepatectomy in Aged Mice"

**GABA Administration Improves Liver Regeneration in Old Mice**

**Author Affiliations:** ^1^Department of Biology, University of North Florida, Jacksonville, Florida. ^2^Department of Hepato-Biliary-Pancreatic and Transplant Surgery, Kyoto University, Kyoto, Japan. ^3^Department of Neuroscience, ^4^Department of Cancer Biology, ^5^Department of Quantitative Health Sciences, and ^7^Division of Transplant Surgery/Department of Transplantation, Mayo Clinic, Jacksonville, Florida. ^6^Department of Physiology and Biomedical Engineering, Mayo Clinic, Rochester, Minnesota.

**Supplemental Table 1.** Serum Profile of Aged Mice After GABA Pre-Administration^a^

|  | **Old-control** | **Old-saline** | **Old-GABA** |
| --- | --- | --- | --- |
| ALT, U/L | 30.6 (6.7) | 22.4 (2.1) | 29.4 (4.7) |
| AST, U/L | 108.4 (11.6) | 143.6 (32.0) | 131.0 (31.9) |
| ALP, U/L | 76.2 (6.0) | 80.8 (9.9) | 63.6 (7.5) |
| Total bilirubin, mg/dL | 0.2 (0.0) | 0.2 (0.0) | 0.2 (0.0) |
| CPK, U/L | 462.0 (54.6) | 553.4 (172.6) | 487.8 (122.1) |
| Total protein, g/dL | 4.7 (0.1) | 4.5 (0.1) | 5.3 (0.1)^b^ |
| Albumin, g/dL | 2.5 (0.0) | 2.4 (0.1) | 2.7 (0.1) |
| Uric acid, mg/dL | 8.8 (0.7) | 9.7 (0.8) | 8.9 (0.2) |
| Total cholesterol, mg/dL | 77.8 (3.8) | 75.0 (9.5) | 90.2 (8.2) |
| Glucose, mg/dL | 93.6 (18.0) | 99.6 (19.8) | 135.8 (3.7) |
| BUN, mg/dL | 31.2 (3.4) | 28.0 (1.8) | 28.0 (2.6) |
| Creatinine, mg/dL | 0.1 (0.0) | 0.1 (0.0) | 0.1 (0.0) |

Abbreviations: ALP, alkaline phosphatase; ALT, alanine aminotransferase; AST, aspartate aminotransferase; BUN, blood urea nitrogen; CPK, creatine phosphokinase.

^a^Biochemical tests for liver function enzymes included ALT, AST, total bilirubin, ALP, albumin, total cholesterol, glucose, BUN, and creatinine. Values are mean (SEM); n=5/group. These results are consistent with a previous report.[37]

^b^Aged mice with or without GABA pretreatment demonstrated no difference in their serum profile after the 7-day treatment period, except in total protein level.
