## Supplemental figures for "GABA Pretreatment Enhances Liver Regeneration Following Partial Hepatectomy in Aged Mice"

### Slide 1
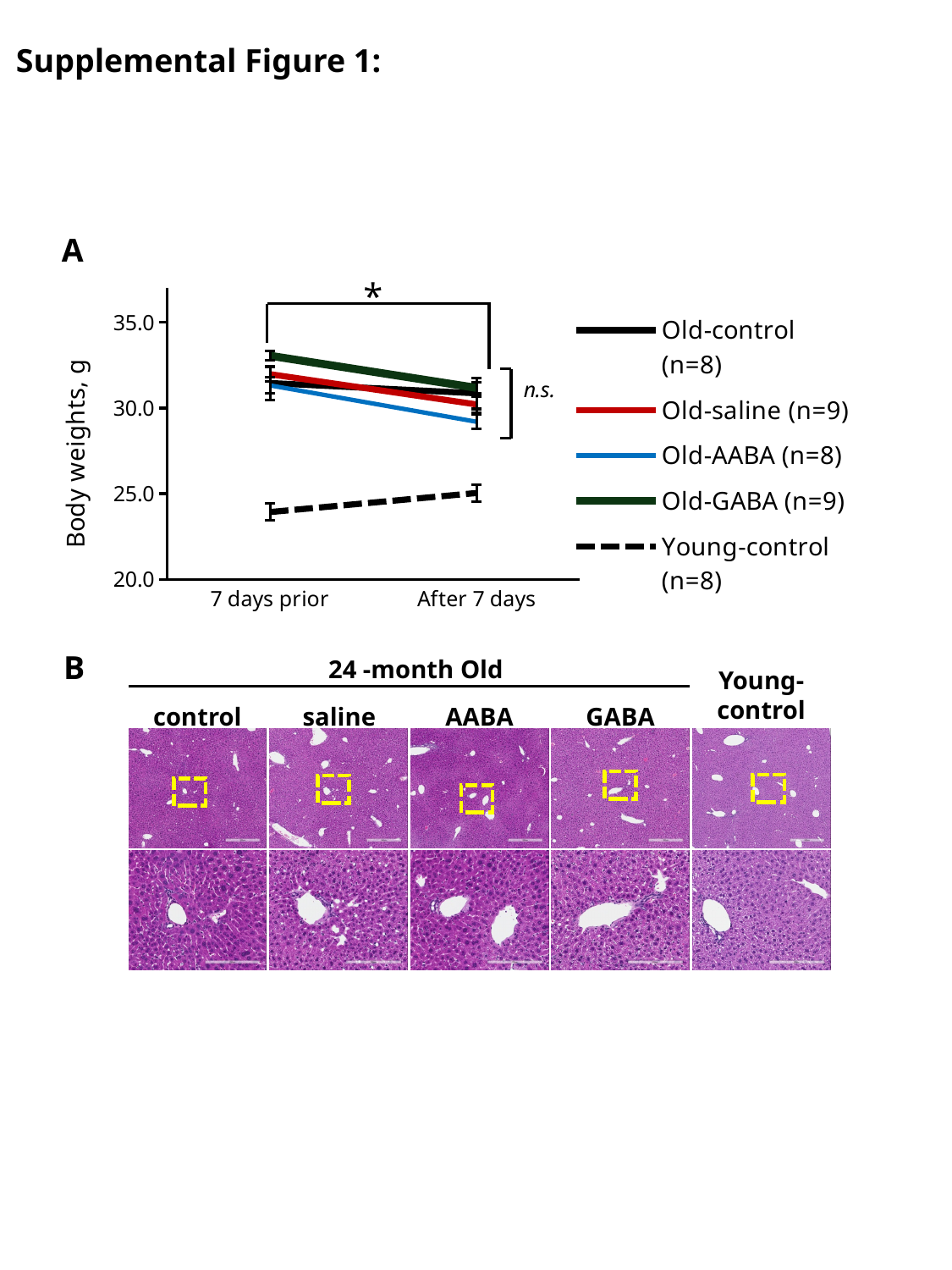

Supplemental Figure 1:
A
#### Chart
| Category | Old-control (n=8) | Old-saline (n=9) | Old-AABA (n=8) | Old-GABA (n=9) | Young-control (n=8) |
|---|---|---|---|---|---|
| 7 days prior | 31.4625 | 31.977777777777778 | 31.325000000000003 | 33.05555555555556 | 23.925 |
| After 7 days | 30.8625 | 30.21111111111111 | 29.200000000000003 | 31.17777777777778 | 25.037499999999998 |B
24 -month Old
control
Young-control
AABA
saline
GABA

### Slide 2
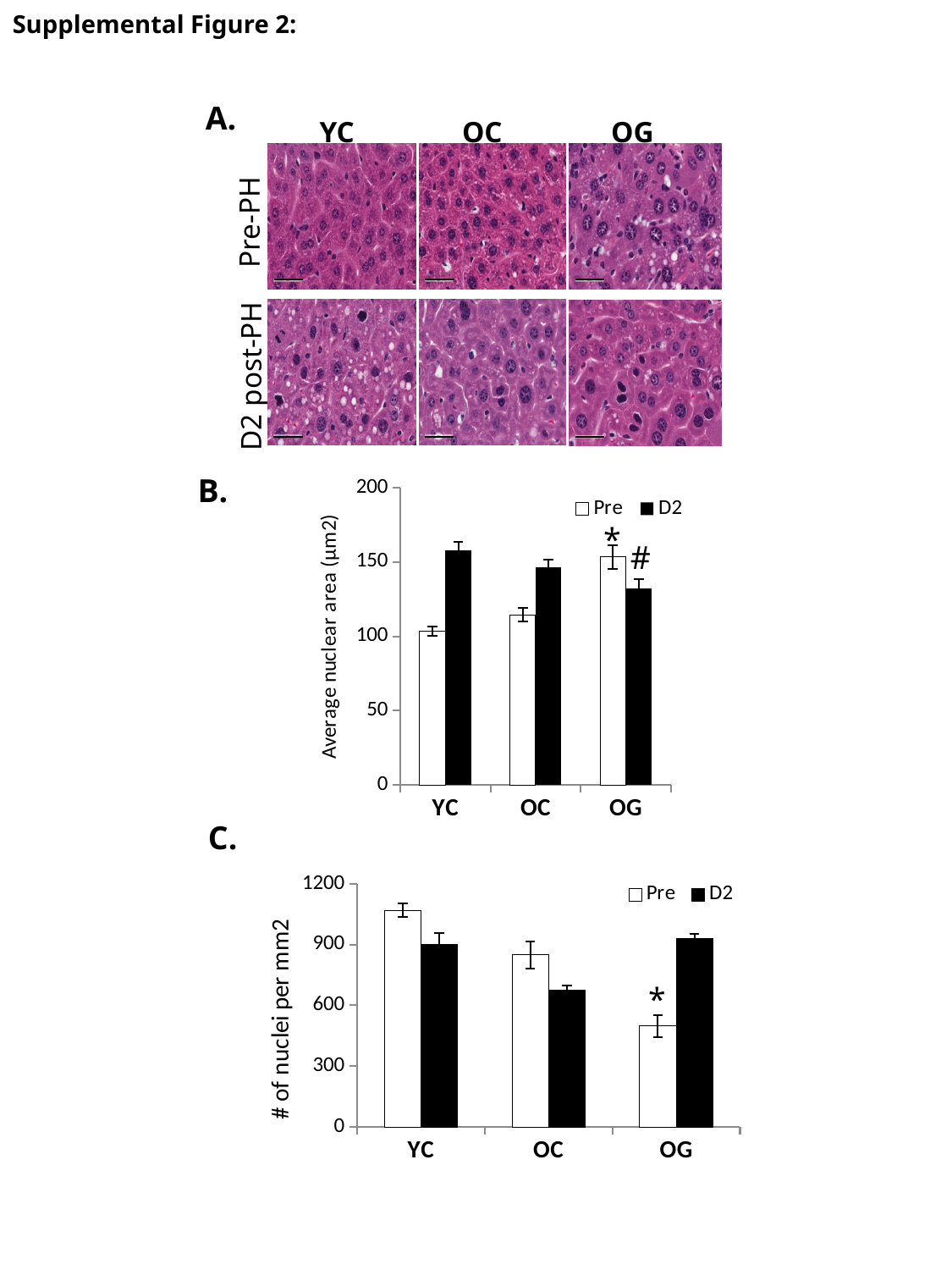

Supplemental Figure 2:
A.
YC
OC
OG
Pre-PH
D2 post-PH
B.
#### Chart
| Category | Pre | D2 |
|---|---|---|
| YC | 103.38 | 157.75 |
| OC | 114.46 | 146.6 |
| OG | 153.3 | 132.0 |*
#
C.
#### Chart
| Category | Pre | D2 |
|---|---|---|
| YC | 1068.715 | 899.0128171866714 |
| OC | 848.5455 | 672.91 |
| OG | 497.31 | 929.9 |*

### Slide 3
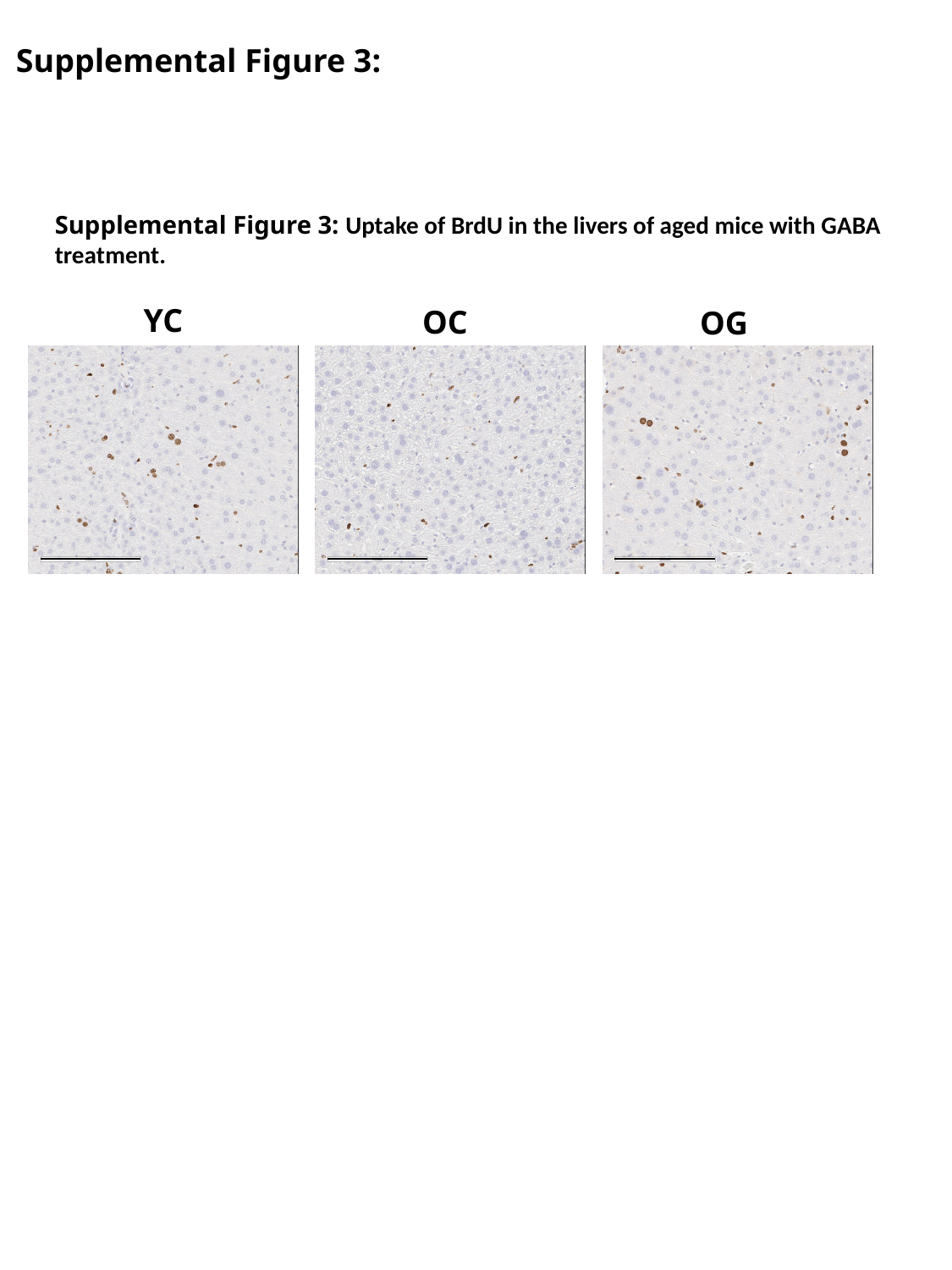

Supplemental Figure 3:
Supplemental Figure 3: Uptake of BrdU in the livers of aged mice with GABA treatment.
YC
OC
OG

### Slide 4
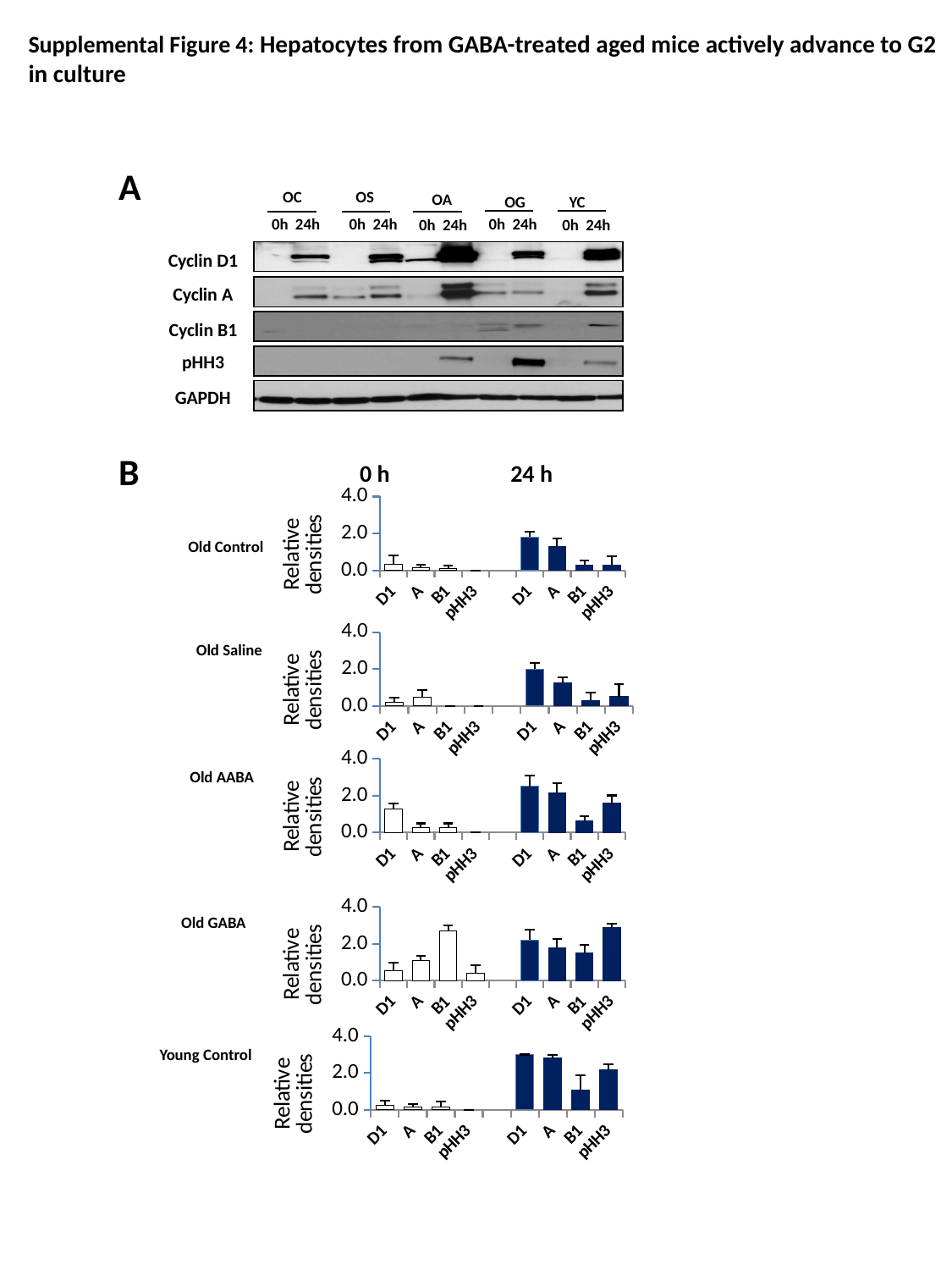

Supplemental Figure 4: Hepatocytes from GABA-treated aged mice actively advance to G2 in culture
A
OS
OC
OA
OG
YC
0h 24h
0h 24h
0h 24h
0h 24h
0h 24h
Cyclin D1
Cyclin A
Cyclin B1
pHH3
GAPDH
B
0 h
24 h
#### Chart
| Category | |
|---|---|
| D1 | 0.33999999999999997 |
| A | 0.16 |
| B1 | 0.1 |
| pHH3 | 0.0 |
| | None |
| D1 | 1.8 |
| A | 1.3 |
| B1 | 0.27999999999999997 |
| pHH3 | 0.3 |Old Control
#### Chart
| Category | |
|---|---|
| D1 | 0.2 |
| A | 0.45 |
| B1 | 0.0 |
| pHH3 | 0.0 |
| | None |
| D1 | 2.0 |
| A | 1.25 |
| B1 | 0.3 |
| pHH3 | 0.5 |Old Saline
#### Chart
| Category | |
|---|---|
| D1 | 1.3 |
| A | 0.25 |
| B1 | 0.25 |
| pHH3 | 0.0 |
| | None |
| D1 | 2.5 |
| A | 2.1599999999999997 |
| B1 | 0.65 |
| pHH3 | 1.6 |Old AABA
#### Chart
| Category | |
|---|---|
| D1 | 0.55 |
| A | 1.1 |
| B1 | 2.7 |
| pHH3 | 0.4 |
| | None |
| D1 | 2.2 |
| A | 1.8 |
| B1 | 1.5 |
| pHH3 | 2.9 |Old GABA
#### Chart
| Category | |
|---|---|
| D1 | 0.2333333333333333 |
| A | 0.16666666666666666 |
| B1 | 0.16666666666666666 |
| pHH3 | 0.0 |
| | None |
| D1 | 3.0 |
| A | 2.8333333333333335 |
| B1 | 1.0833333333333333 |
| pHH3 | 2.1666666666666665 |Young Control

### Slide 5
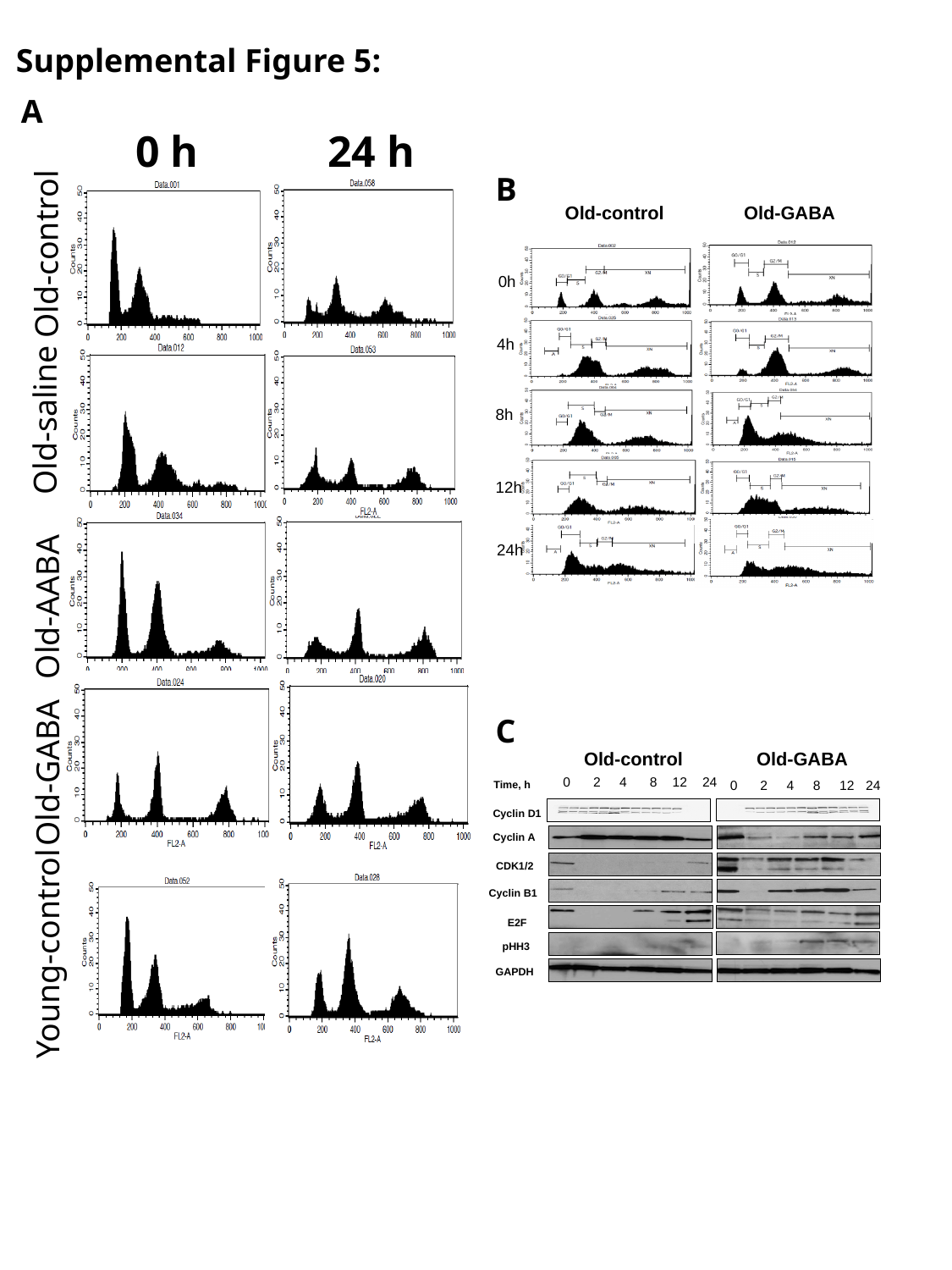

Supplemental Figure 5:
A
0 h
24 h
B
Old-control
Old-GABA
Old-control
0h
4h
8h
12h
24h
Old-saline
Old-AABA
C
Old-control
Old-GABA
Old-GABA
0 2 4 8 12 24
 0 2 4 8 12 24
Time, h
Cyclin D1
Cyclin A
CDK1/2
Cyclin B1
E2F
pHH3
GAPDH
Young-control

### Slide 6
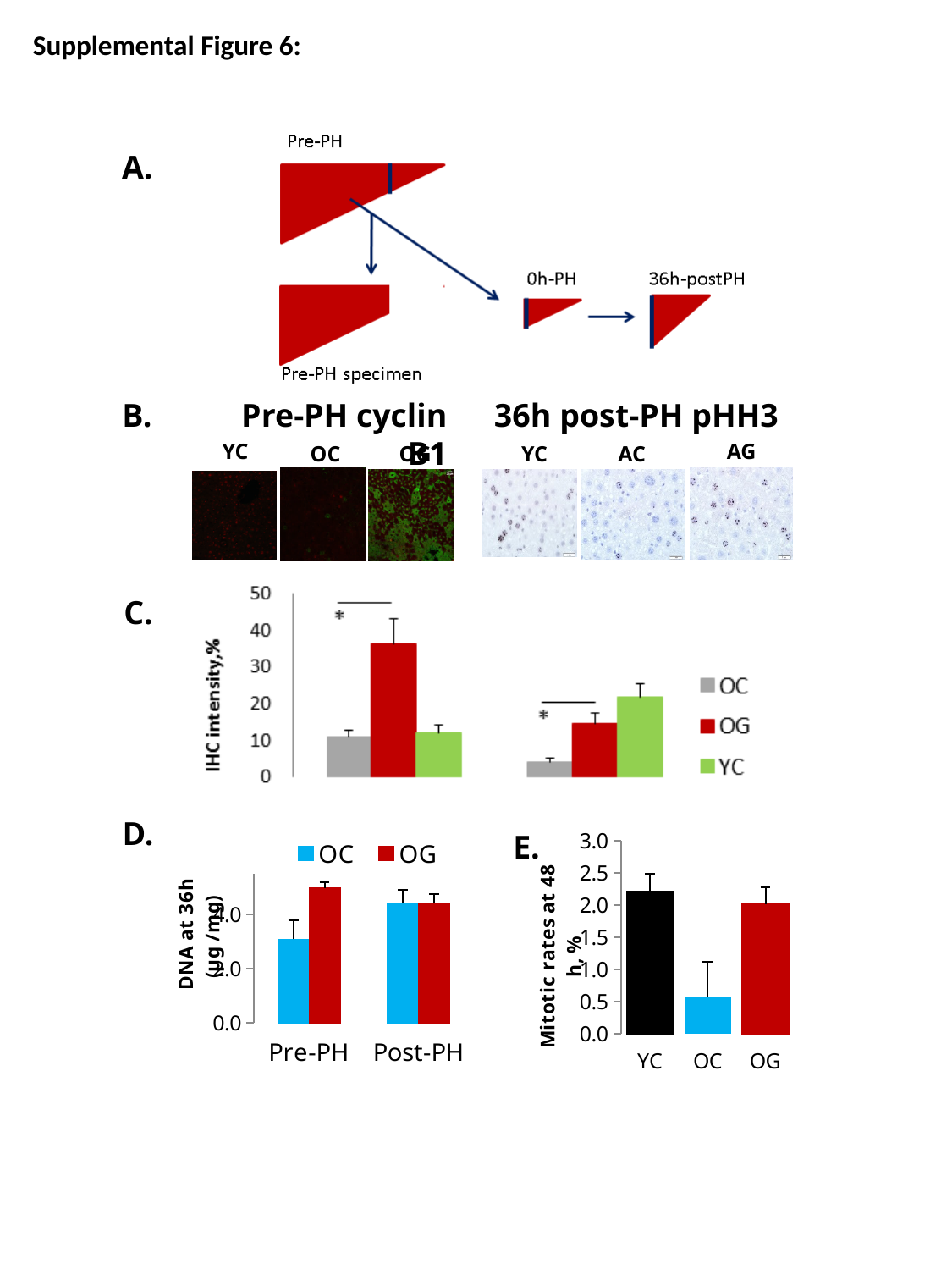

Supplemental Figure 6:
A.
B.
Pre-PH cyclin B1
36h post-PH pHH3
YC
AG
OC
OG
YC
AC
C.
D.
E.
#### Chart
| Category | OC | OG |
|---|---|---|
| Pre-PH | 3.0791031420736976 | 4.972903775830436 |
| Post-PH | 4.40078300287516 | 4.388830618963066 |
#### Chart
| Category | |
|---|---|
| YC | 2.2153846153846155 |
| OC | 0.5774278215223098 |
| OG | 2.013888888888889 |

### Slide 7
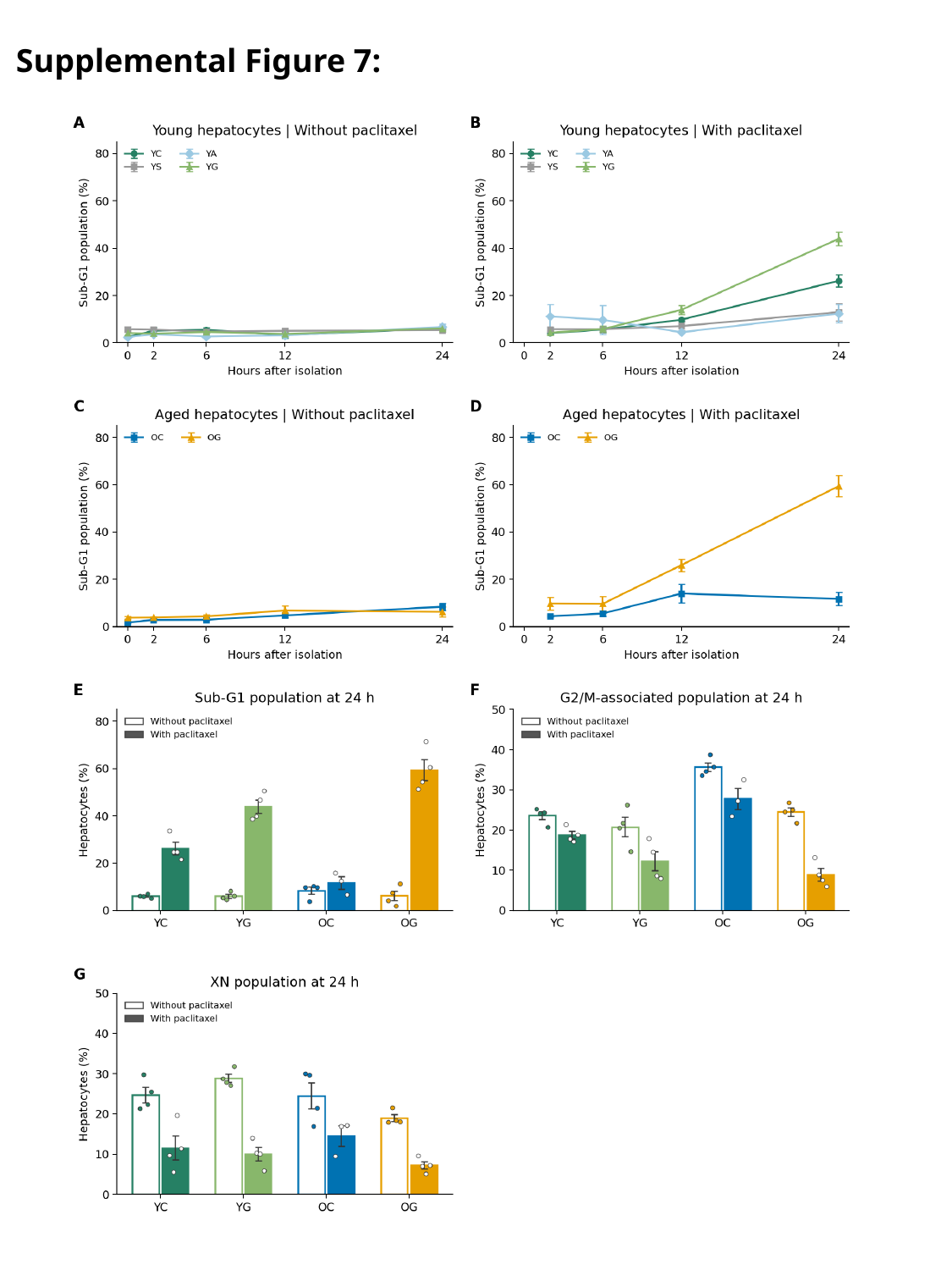

Supplemental Figure 7:

### Slide 8
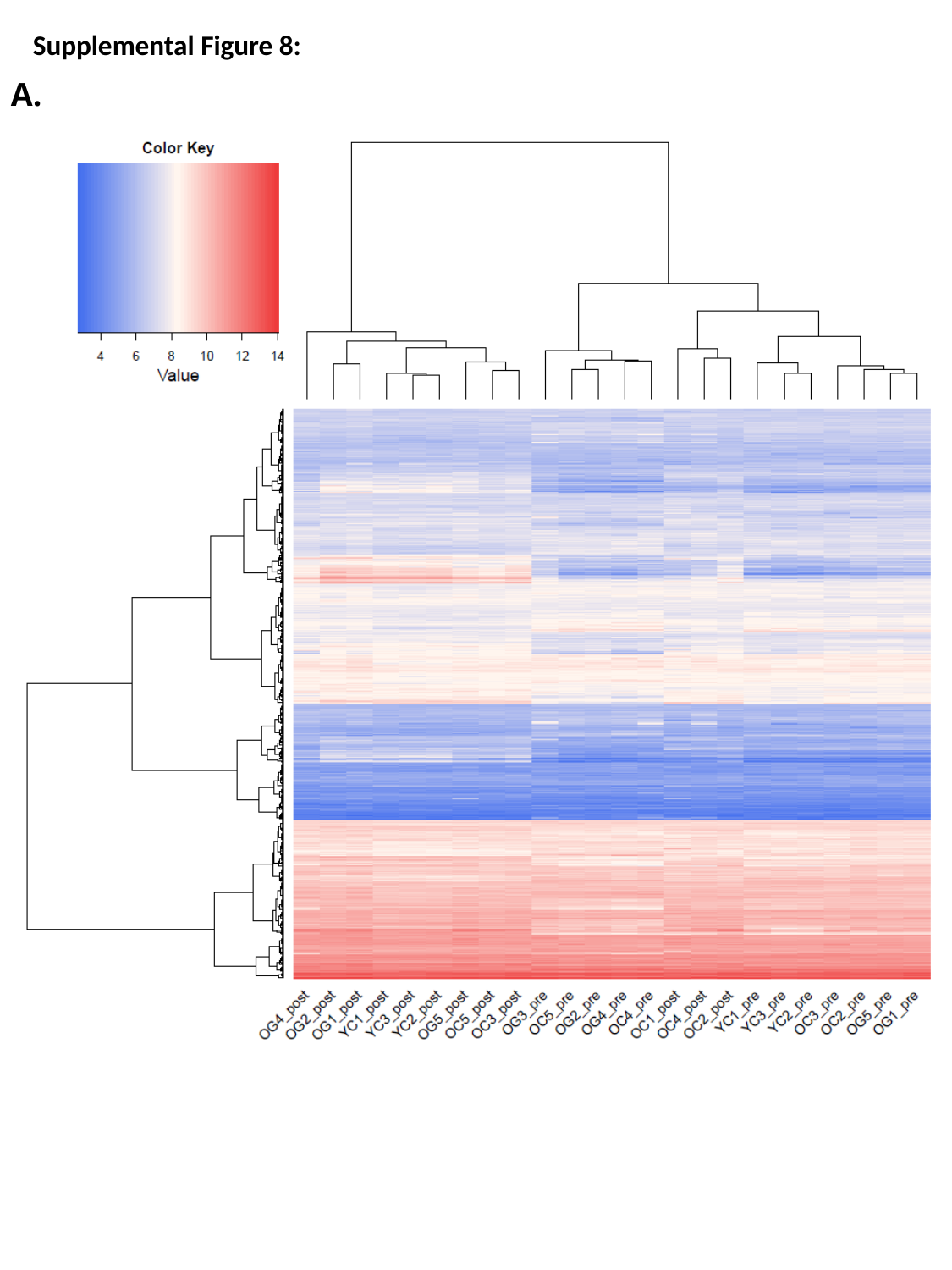

Supplemental Figure 8:
A.

### Slide 9
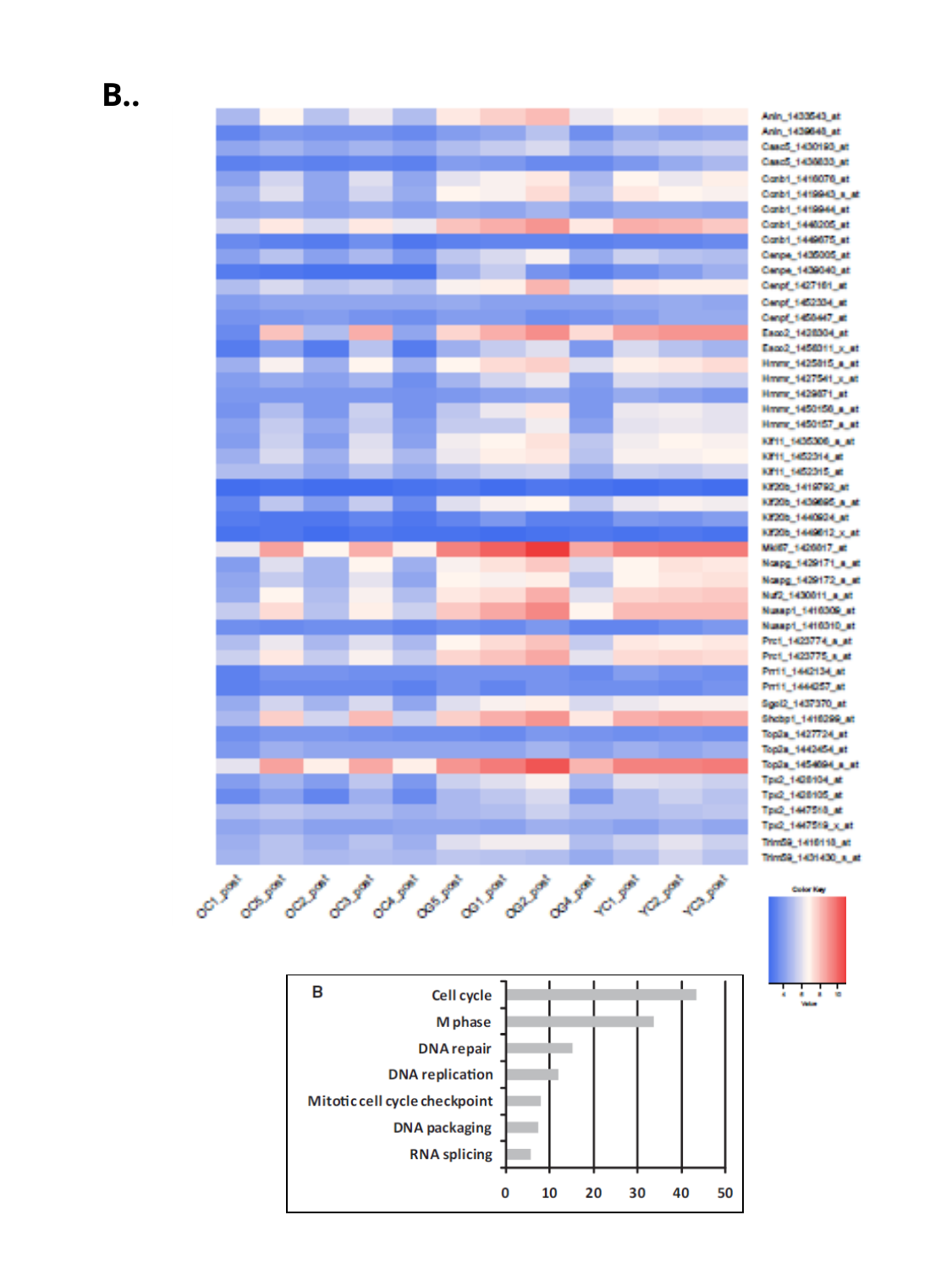

B..
