## Supplementary material for "GABA Pretreatment Enhances Liver Regeneration Following Partial Hepatectomy in Aged Mice": Detail methods

**Materials and Methods**

**Animals**

Young male inbred C57BL/6 mice (2-6 months of age; Harlan Laboratories, Indianapolis, IN, USA) and aged male inbred C57BL/6 mice (20–24 months of age; National Institute on Aging, Bethesda, MD, USA) were housed under specific pathogen-free conditions with a 12-hour light/dark cycle and free access to food and water. All experimental protocols were approved by the Institutional Animal Care and Use Committee at Mayo Clinic (Protocol Nos. A68412 and A1233-16) and were performed in accordance with institutional animal care and ARRIVE guidelines. Additional cohorts of young and aged mice were used for selected experimental analyses.

**Antibodies and reagents**

γ-Aminobutyric acid (GABA; A5835), DL-2-aminobutyric acid (α-aminobutyric acid; AABA; 162663), collagenase (C5138), protease inhibitor cocktail (P8340), phosphatase inhibitor cocktails 2 (P5726) and 3 (P0044), paclitaxel (PHL89806), propidium iodide (PI), and dimethyl sulfoxide (DMSO; D8418) were obtained from Sigma-Aldrich (St. Louis, MO, USA). Bromodeoxyuridine (BrdU; B23151) was obtained from Invitrogen.

Primary antibodies against cyclin D1 (sc-753), cyclin A (sc-596), cyclin B1 (sc-245), and CDK1/2 (sc-53219) were obtained from Santa Cruz Biotechnology. Additional primary antibodies included phosphorylated histone H3 at serine 10 (pHH3; 9701A; Cell Signaling Technology), Ki67 (ab15580; Abcam), Wee1 (3120; BioVision), and glyceraldehyde-3-phosphate dehydrogenase (GAPDH; IMG-5019A-2; Imgenex).

Horseradish peroxidase (HRP)-conjugated goat anti-rabbit IgG (4010-05) and goat anti-mouse IgG (1012-05) secondary antibodies were obtained from SouthernBiotech (Birmingham, AL, USA). Fluorophore-conjugated secondary antibodies included Alexa Fluor 488, Alexa Fluor 568, Alexa Fluor 594, and Alexa Fluor 647 conjugates.

A comprehensive list of primary and secondary antibodies, including catalog numbers, host species, dilutions, and experimental applications, is provided in Supplemental Table S3.

**Experimental design and GABA administration**

Mice were grouped according to age and pretreatment condition. The principal experimental groups comprised young untreated control (YC), aged untreated control (OC), and GABA-pretreated aged (OG) mice. Additional experimental groups included aged saline-treated (OS), aged AABA-treated (OA), young saline-treated (YS), young AABA-treated (YA), and young GABA-pretreated (YG) mice, where indicated.

Mice received daily intraperitoneal injections of 500 µmol GABA or 500 µmol AABA dissolved in 0.5 mL saline, or 0.5 mL saline alone, for seven days and 10 minutes before partial hepatectomy (PH) or primary hepatocyte isolation, as previously described [reference]. Untreated control mice received no pretreatment injections.

Systemic GABA administration was discontinued following PH or primary hepatocyte isolation. Additional GABA exposure in selected ex vivo experiments was performed separately, as indicated.

Body weights were recorded before treatment initiation, daily, following the seven-day pretreatment period, and at designated postoperative or terminal collection timepoints. The experimental design and tissue collection schedule are illustrated in Figure 1A.

**Mouse two-thirds partial hepatectomy**

Two-thirds partial hepatectomy was performed in young and aged mice under isoflurane anesthesia (Piramal Healthcare, PA, USA), as previously described by Mitchell and Willenbring [26].

Briefly, following a mid-abdominal incision, surrounding hepatic ligaments and membranes were divided. The left lateral hepatic lobe was resected following ligation at its base, and the median hepatic lobe was resected following ligation between the gallbladder and the suprahepatic inferior vena cava, resulting in removal of approximately two-thirds of the liver. Following abdominal closure, mice received 1.0 mL lactated Ringer's solution subcutaneously and were placed on a warming pad until recovery from anesthesia. Cefamandole nafate (30 mg/kg; Oakwood Chemical, West Columbia, SC, USA) was administered subcutaneously before surgery and 24 hours postoperatively. For perioperative and postoperative analgesia, buprenorphine (0.05 mg/kg; Reckitt Benckiser Healthcare, Hull, UK) was administered subcutaneously before surgery and every 12 hours for two days following surgery. Following surgery, mice were maintained under temperature-controlled conditions with free access to food and water.

Liver specimens representing the pre-PH condition were obtained following completion of the pretreatment regimen. Post-PH liver tissues were collected at 2 hours following PH (designated Day 0) and at designated timepoints from Days 1–7. Additional specimens were collected at 36 and 48 hours following PH for selected molecular and histological analyses. Liver tissues were processed for histological examination, immunohistochemistry, protein extraction, DNA extraction, or RNA extraction, as appropriate for the respective experimental procedures.

**Assessment of body weight and relative liver mass recovery**

Body weights were recorded before initiation of the pretreatment regimen, daily, following seven days of treatment, and at designated timepoints following PH. Changes in body weight were evaluated as indicators of the physiological response to pretreatment and surgical intervention. The left lateral and median hepatic lobes were weighed following resection. At the designated postoperative collection timepoint, the remaining liver tissue was harvested and weighed.

The estimated original liver weight was calculated by dividing the combined weight of the resected hepatic lobes by the estimated proportion of the liver removed during PH. Relative liver mass recovery was calculated using the following formula:

Relative liver mass recovery (%) = [Liver remnant weight at collection / (Resected liver weight / 0.70)] × 100.

Relative liver mass recovery was evaluated across the postoperative collection timepoints to assess differences in hepatic regeneration among YC, OC, and OG mice. Individual animal records, including body weights, resected liver weights, remnant liver weights, surgery dates, and tissue collection dates, were used to establish the corresponding experimental timepoints.

**Serum biochemical analysis**

Blood samples were collected from young and aged mice subjected to the designated pretreatment regimens. Serum biochemical parameters were evaluated to assess systemic and hepatic physiological responses to GABA, AABA, and saline administration. Serum biochemical results are presented in Supplemental Table S1.

**Bromodeoxyuridine administration and detection**

To evaluate DNA synthesis occurring during the pretreatment period, mice received bromodeoxyuridine (BrdU; 1 mg/mL) in drinking water and daily intraperitoneal injections of GABA or AABA (50 mg in 0.5 mL saline per mouse per day), or saline alone (0.5 mL per mouse per day), for seven days. On Day 8, mice were euthanized, and liver tissues were harvested without PH for assessment of BrdU incorporation. BrdU incorporation was assessed by immunohistochemical detection of nuclear BrdU immunoreactivity in liver sections. Stained sections were digitally scanned using an Aperio ScanScope XT Digital Slide Scanner (Aperio Technologies) with a ×20 objective. BrdU incorporation was used as an indicator of DNA synthesis during the pretreatment period, rather than as a direct measurement of completed hepatocyte division.

**Primary hepatocyte isolation**

Primary hepatocytes were isolated from young and aged C57BL/6 mice following completion of the designated pretreatment regimens using a two-step collagenase perfusion method. Mice were anesthetized by intraperitoneal administration of ketamine (100 mg/kg; Hospira, Lake Forest, IL, USA) and xylazine (10 mg/kg; LLOYD, Shenandoah, IA, USA). Liver digestion was performed by perfusion of 0.05% collagenase (C5138; Sigma-Aldrich) through the portal vein. Following tissue dissociation, the resulting cell suspension was centrifuged three times at 50 × g for 1 minute. The resulting cell pellet was collected as the hepatocyte-enriched fraction. Cell viability was determined using the trypan blue exclusion method. Hepatocyte purity ranged from 70% to 95%, as determined by flow cytometric analysis. Freshly isolated hepatocytes were either processed immediately for baseline analyses or maintained in primary culture for subsequent experimental procedures.

**Primary hepatocyte culture**

Isolated mouse primary hepatocytes were maintained on rat-tail collagen-coated tissue culture plates in a 1:1 mixture of Dulbecco's modified Eagle medium (DMEM; 1188028; Gibco) and HepatoZYME medium (17705-021; Gibco), supplemented with 10% fetal bovine serum (FBS) and antibiotic–antimycotic solution. Cells were maintained at 37°C in a humidified incubator containing 5% CO₂ (800WJ; Thermo Scientific). For selected experimental procedures, hepatocytes were plated or subsequently maintained in culture medium containing 1% FBS. For experiments requiring cell collection, hepatocytes were washed twice with Dulbecco's phosphate-buffered saline (DPBS) and harvested by treatment with 0.25% trypsin–EDTA.

**Crystal Violet Assay:**

Growth-associated changes in primary hepatocyte cultures were evaluated using the crystal violet assay, as previously described by Oliver et al. [reference]. Primary hepatocytes isolated from young and aged mice subjected to the designated pretreatment regimens were seeded into collagen-coated 96-well plates in triplicate at a density of 5 × 10³ cells per well. Cells were maintained in a 1:1 mixture of DMEM and HepatoZYME medium supplemented with 10% FBS. At designated culture timepoints, the culture medium was removed, and cells were washed with DPBS, fixed with 100% methanol, and stained with 1% crystal violet prepared in 0.01 M borate buffer (pH 8.9). Excess stain was removed by repeated washing with water. Representative images of stained cultures were obtained before quantification.

Cell-associated dye was eluted using a 1:1 (v/v) mixture of ethanol and 0.01 M hydrochloric acid. Absorbance was measured at 650 nm using a microplate reader. Relative adherent cellular biomass was calculated by normalizing absorbance measurements at each culture timepoint to the initial 2-hour measurement:

Relative adherent cellular biomass = A₆₅₀ at the designated timepoint / A₆₅₀ at 2 hours.

Measurements presented in Figure 3A were obtained at 2, 4, 6, 12, 24, and 48 hours following plating. Technical replicate measurements were averaged for each biological replicate before group-level analysis. The assay was used to assess changes in adherent cellular biomass, which may reflect differences in cell number, attachment, survival, and cellular growth.

**Flow cytometric analysis of hepatocyte DNA-content distributions**

Cellular DNA content in primary hepatocytes isolated from young and aged mice was assessed by propidium iodide staining and flow cytometry. Immediately following hepatocyte isolation, an aliquot of approximately 10⁷ cells was collected by centrifugation, resuspended in ice-cold phosphate-buffered saline (PBS), and fixed in 4.5 mL of 70% ethanol for baseline DNA-content analysis. The remaining hepatocytes were seeded into six-well tissue culture plates at a density of 5 × 10⁴ cells per well, in duplicate for each collection timepoint. At designated timepoints following isolation, cultured hepatocytes were harvested by trypsinization and collected by centrifugation at 1,800 rpm for 5 minutes. Cells were fixed in 4.5 mL of 70% ethanol and stored at −20°C until analysis.

For DNA-content analysis, fixed cells were collected by centrifugation and resuspended in PBS containing 50 µg/mL PI, 0.25% (v/v) Triton X-100, and 100 µg/mL RNase A. Cells were incubated in the dark for 45 minutes at 37°C. Stained cell suspensions were passed through a 45 µm cell strainer to minimize cellular aggregates.

Cellular DNA content was measured using a FACSort flow cytometer (Becton Dickinson, Heidelberg, Germany), with PI-associated red fluorescence collected using the FL2 detector. Hepatocyte populations were selected using forward- and side-scatter characteristics, and doublets were excluded using doublet discrimination. Data from 10,000 events per sample were acquired in duplicate as dot plots and DNA-content histograms using CellQuest software (Becton Dickinson).

DNA-content distributions were classified into populations originally designated G0/G1, S, G2/M, and XN. The XN population was intended to represent cells with DNA content exceeding 8N. A low-DNA-content population, designated sub-G1, was additionally evaluated in selected experiments.

Two experimental series were conducted for OC and OG hepatocytes. Hepatocytes were analyzed at 0, 2, 4, 6, 8, 12, and 24 hours following isolation. In the second series, hepatocytes were analyzed at 0, 2, 6, 12, and 24 hours. For the combined temporal analysis, measurements from the two aged-hepatocyte experimental series were pooled at shared collection timepoints. Available replicate numbers varied according to group and collection timepoint. No values were imputed for missing measurements.

Given the physiological polyploidy of hepatocytes, DNA-content distributions were interpreted as G0/G1-associated, S-associated, G2/M-associated, and high-DNA-content populations rather than unequivocal assignments of conventional cell-cycle phases. DNA-content findings were evaluated in conjunction with cell-cycle-associated protein expression, BrdU incorporation, and functional responses to regenerative and antimitotic stimuli.

**Flow cytometric analysis of cell-cycle-associated protein expression**

Primary hepatocytes isolated from young and aged mice subjected to the designated pretreatment regimens were seeded into six-well tissue culture plates at a density of 5 × 10⁴ cells per well, in duplicate for each collection timepoint.

Hepatocytes were harvested immediately following isolation and at designated timepoints during primary culture, including 2, 4, 6, and 24 hours. Cells were harvested by trypsinization, collected by centrifugation at 2,000 rpm, resuspended in ice-cold PBS, and fixed with 4.5 mL of 100% methanol. Fixed cells were stored at −20°C until analysis. Cells were incubated for 2 hours with primary antibodies against cyclin D1 (sc-753; 1:500), cyclin B1 (sc-245; 1:500), and phosphorylated histone H3 at serine 10 (pHH3; 9701A; 1:1000). Cells were subsequently washed three times with PBS and incubated with the corresponding fluorophore-conjugated secondary antibodies for 30 minutes.

Cyclin D1, cyclin B1, and pHH3 immunoreactivity was detected using Alexa Fluor 488, Alexa Fluor 568, and Alexa Fluor 647, respectively. Stained cell suspensions were passed through a 45 µm cell strainer to minimize cellular aggregates. Flow cytometric analysis was performed using a BD FACSAria II flow cytometer (BD Biosciences) equipped with a 100 µm nozzle operating at 20 psi. The initial cell population was selected using forward-scatter area (FSC-A) and side-scatter area (SSC-A). Side-scatter pulse-height and pulse-width discrimination (SSC-H versus SSC-W) was subsequently applied to minimize the inclusion of cellular aggregates. Selected archived analyses additionally employed FSC-H versus FSC-W discrimination. Fluorescence associated with cyclin D1, cyclin B1, and pHH3 was measured using the FITC-A, PE-A, and APC-A detection channels, respectively. Unstained, single-color, dual-color, and triple-color staining controls were included. These controls were used to assess background fluorescence, fluorescence-positive population boundaries, and spectral overlap.

Flow cytometry data were analyzed using BD FACSDiva software, version 8.0 (BD Biosciences). The proportion of cells positive for each individual cell-cycle-associated protein was determined relative to the corresponding gated parent population. The number of acquired events and events retained following scatter-based gating varied among samples. Original experimental reports document acquisition of up to 90,000 events per sample, with most experimental samples containing approximately 45,000 acquired events. Final gated event counts were sample dependent.

**Additional GABA exposure during primary hepatocyte culture**

Selected antibody-based flow cytometry experiments included four culture conditions, corresponding to hepatocytes obtained from untreated aged mice and GABA-pretreated aged mice, each maintained with or without an additional experimental intervention during primary culture.

The original FACSDiva worksheets identified these conditions as OC−, OC+, OG−, and OG+. The corresponding compiled experimental workbook identified conditions designated UT, UT + GABA, GABA, and GABA + GABA. The positive conditions involved additional GABA exposure during primary hepatocyte culture, whereas the negative conditions represented cultures without additional GABA exposure. Cell-cycle-associated protein expression was assessed by flow cytometry at the designated collection timepoints using the procedures described above.

**Paclitaxel treatment and assessment of hepatocyte susceptibility to mitotic disruption**

To investigate whether GABA pretreatment altered hepatocyte susceptibility to mitotic disruption, primary hepatocytes were isolated from young and aged mice using the two-step collagenase perfusion method described above. Isolated hepatocytes were cultured in the presence or absence of 20 nM paclitaxel (Taxol; PHL89806; Sigma-Aldrich). Corresponding cultures maintained without paclitaxel served as controls. Changes in adherent cellular biomass following paclitaxel exposure were assessed over a 48-hour culture period using the crystal violet assay described above. In parallel experiments, hepatocytes were collected at designated timepoints following paclitaxel exposure and subjected to PI staining and flow cytometric DNA-content analysis. Measurements were obtained at 2, 6, 12, and 24 hours following exposure, with freshly isolated hepatocytes providing baseline measurements. The proportion of events within the sub-G1 DNA-content population was determined as an apoptosis-associated indicator of DNA fragmentation. Changes in G0/G1-associated, S-associated, G2/M-associated, and XN populations were also examined. Paclitaxel-treated cultures were compared with corresponding untreated cultures within each pretreatment group, with particular emphasis on the 24-hour endpoint. The principal experimental groups included hepatocytes isolated from four independent animals per group, with available replicate numbers indicated for individual analyses. The sub-G1 population was interpreted as an apoptosis-associated DNA-content population rather than an independent confirmation of apoptosis.

**Histological analysis and immunohistochemistry**

Liver tissues collected before and after PH were fixed in formalin, embedded in paraffin, and sectioned at a thickness of 5 µm. Selected sections were stained with hematoxylin and eosin (H&E) for evaluation of general hepatic architecture. For immunohistochemical analysis, formalin-fixed, paraffin-embedded liver sections were deparaffinized in xylene, followed by heat-induced antigen retrieval in citrate buffer (pH 6.0) using a pressure cooker for 5 minutes. Following blocking of endogenous peroxidase activity and nonspecific protein binding, sections were incubated overnight at 4°C with primary antibodies against cyclin D1, cyclin A, and cyclin B1 (1:500), pHH3 (1:1000), and Ki67 (1:1000). Immunoreactivity for cyclins D1, A, and B1 and Ki67 was detected using the avidin–biotin–peroxidase complex method (Vectastain ABC Kit) with 3,3′-diaminobenzidine (DAB) as the chromogenic substrate (Vector Laboratories). Sections were counterstained with hematoxylin and examined using an Axiovert 40 CFL inverted microscope (Carl Zeiss Microscopy). Stained sections were subsequently scanned using an Aperio ScanScope XT Digital Slide Scanner for quantitative image analysis.

**Digital image analysis**

Digital images of stained liver sections were acquired using an Aperio ScanScope XT Digital Slide Scanner (Aperio Technologies, Vista, CA, USA) with a ×20 objective. Tissue sections were visually evaluated to obtain semiquantitative estimates of the proportion of positively stained hepatocytes and to identify regions of nonspecific staining. Visual assessments were used for quality assurance of the automated digital image analysis. Whole-tissue quantitative image analysis was performed using Aperio ImageScope and Aperio Spectrum software. Image analysis algorithms were modified to distinguish hepatocytes, nonparenchymal cells, and background regions. Modified Aperio Nuclear V9, Color Deconvolution V9, and colocalization algorithms were applied as appropriate for individual antibodies and their subcellular staining patterns. Positive cytoplasmic immunoreactivity was defined as medium or high staining intensity for cyclins A and B1. Positive nuclear immunoreactivity was defined as weak (1+) or greater staining intensity for cyclin A, cyclin D1, Ki67, and pHH3. The percentage of positively stained hepatocytes was calculated relative to the total number of hepatocytes identified within the analyzed tissue regions.

**Hepatocyte nuclear morphometric analysis**

Nuclear morphometric measurements were obtained from digitally scanned liver sections collected before PH and at designated timepoints during the seven-day postoperative period. Quantitative morphometric analysis was performed using the Aperio IHC Nuclear Algorithm applied to pHH3-stained liver sections. Original Aperio Spectrum analysis reports generated using the modified nuclear DAB algorithm were used to obtain nuclear measurements and tissue area. The total number of detected nuclei, analyzed tissue area (mm²), and average nuclear cross-sectional area (µm²) were obtained from the software-generated image analysis reports. Nuclear density was calculated by dividing the total number of detected nuclei by the corresponding analyzed tissue area:

Nuclear density (nuclei/mm²) = Total number of detected nuclei / Analyzed tissue area (mm²).

Nuclear cross-sectional area and nuclear density were evaluated as independent morphological parameters associated with GABA pretreatment and subsequent liver regeneration. These measurements were interpreted in conjunction with DNA-content distributions and cell-cycle-associated protein expression rather than as direct measurements of hepatocyte ploidy or completed cell division.

**Immunofluorescence staining and Confocal microscopy:**

Immunofluorescence staining was performed to examine the expression and subcellular localization of selected cell-cycle-associated proteins. Fluorescently labeled specimens were examined using a Zeiss LSM 880 confocal microscope (Carl Zeiss Microscopy, Jena, Germany) equipped with either a ×10 objective (EC Plan-Neofluar ×10/0.3 M27) or a ×40 oil-immersion objective (EC Plan-Neofluar ×40/1.30 Oil DIC M27).

Images were acquired at a resolution of 1,024 × 1,024 pixels with a pixel dwell time of 0.51 µs. Fluorescence channels were acquired sequentially to minimize spectral overlap. DAPI was excited using a 405 nm diode laser, with emission collected between 420 and 480 nm using a photomultiplier tube (PMT). Alexa Fluor 488 was excited using a 488 nm argon laser, with emission collected between 505 and 550 nm using a gallium arsenide phosphide (GaAsP) PMT. Alexa Fluor 594 was excited using a 594 nm helium–neon laser, with emission collected between 615 and 735 nm using a PMT.

Detector gain settings for Alexa Fluor 488 and Alexa Fluor 594 were established using young control samples to minimize fluorescence saturation. Identical acquisition settings were subsequently applied across age and treatment groups without further modification.

**Protein extraction and quantification**

Whole-liver protein extracts were obtained by homogenizing frozen liver tissue in radioimmunoprecipitation assay (RIPA) buffer containing 50 mM Tris-HCl (pH 7.4), 150 mM NaCl, and 0.1% SDS, or in a denaturing buffer containing 8 M urea and 4% SDS, supplemented with protease and phosphatase inhibitors. Tissue homogenates were clarified by centrifugation at 14,000 rpm for 10 minutes at 4°C, and the resulting protein extracts were stored at −80°C until analysis. Protein lysates from cultured primary hepatocytes were prepared using 8 M urea and 4% SDS supplemented with protease and phosphatase inhibitors. Samples were sonicated for 5 seconds on ice and centrifuged at 14,000 rpm for 10 minutes at 4°C to remove cellular debris. Clarified cell lysates were stored at −20°C until analysis. Protein concentrations were determined using the bicinchoninic acid (BCA) protein assay (23225; Thermo Fisher Scientific) against a bovine serum albumin standard curve according to the manufacturer's instructions.

**Western blotting**

Expression of cell-cycle-associated and other regulatory proteins was assessed by Western blotting using whole-liver protein extracts and lysates of isolated primary hepatocytes. Protein samples were separated by sodium dodecyl sulfate–polyacrylamide gel electrophoresis (SDS-PAGE) and transferred to nitrocellulose membranes. Membranes were blocked with 5% nonfat milk in Tris-buffered saline containing Tween 20 (TBS-T) for 30–60 minutes at room temperature, followed by incubation with the appropriate primary antibodies overnight at 4°C. Following washing, membranes were incubated with appropriate HRP-conjugated secondary antibodies for 1 hour at room temperature. The archived protocol specified a 1:500 dilution for the HRP-conjugated goat anti-rabbit secondary antibody. Immunoreactive protein bands were visualized by exposure to autoradiographic film. Films were subsequently digitized for densitometric analysis using ImageJ software (National Institutes of Health). Protein band intensities were normalized to the corresponding GAPDH loading control, where applicable. Ponceau staining was additionally quantified as a measure of total protein loading where available. Western blot analyses of primary hepatocyte lysates included comparisons of freshly isolated hepatocytes and hepatocytes maintained in culture for 24 hours. Additional temporal analyses included samples collected at 0, 2, 4, 8, 12, and 24 hours following isolation.

Whole-liver protein extracts obtained before PH and on Day 2 following PH were examined for selected proteins associated with cell-cycle progression and checkpoint regulation, including GADD45, FoxM1B, and Wee1. The original whole-liver Western blot protocol specified analysis of a minimum of three independent liver samples per collection timepoint.

**Quantification of liver tissue DNA yield**

Total DNA was extracted from weighed liver tissue specimens obtained from young and aged mice subjected to the designated pretreatment regimens before and after PH. DNA concentrations and A260/A280 absorbance ratios were determined for individual tissue extracts. Total recovered DNA was calculated from the measured DNA concentration and final extract volume. DNA yield was normalized to the weight of the corresponding liver tissue sample and expressed as ng DNA per mg liver tissue:

DNA yield (ng/mg) = [DNA concentration (ng/µL) × Final extract volume (µL)] / Tissue weight (mg).

Archived calculation records were consistent with a final DNA extract volume of 250 µL. Tissue DNA yield was evaluated as a bulk tissue measurement and was not interpreted as a direct measure of DNA content per hepatocyte, hepatocyte ploidy, or DNA replication.

**RNA extraction and gene-expression profiling**

RNA extraction and gene-expression profiling were performed by the Biospecimens Accessioning and Processing and Gene Expression cores at Mayo Clinic, Rochester, MN, USA. Total RNA was extracted from frozen liver tissues using the RNeasy Kit (Qiagen, Germany) according to the manufacturer's instructions. The extraction procedure included proteinase K digestion, RNA isolation, DNase treatment, and RNA purification. Sample preparation and RNA extraction were performed under RNase-free conditions using RNaseZap-treated equipment and working surfaces (Ambion). RNA concentration was determined using a NanoDrop spectrophotometer (Thermo Fisher Scientific). RNA quality was assessed by determination of RNA integrity numbers (RIN) and electrophoretic examination. For microarray analysis, purified RNA was reverse transcribed into complementary DNA (cDNA), followed by in vitro transcription using the BioArray HighYield RNA Transcript Labeling Kit (Enzo) to generate biotin-labeled complementary RNA (cRNA).

Labeled cRNA was fragmented according to Affymetrix standard protocols and hybridized overnight at 45°C to Affymetrix Mouse Genome 430 2.0 arrays. Arrays were subsequently washed using an Affymetrix Fluidics Workstation and scanned according to the manufacturer's instructions.

**Transcriptomic experimental design**

Gene-expression profiles were examined in liver tissues obtained from YC, OC, and OG mice before and after PH to investigate transcriptional changes associated with age, GABA pretreatment, and regenerative responsiveness. The original cell-cycle-focused experimental description identified liver specimens from young mice aged 4–6 months and aged mice approximately 24 months of age, collected before PH and at 36 hours following PH, with five animals per experimental group. Subsequent archived microarray analyses described liver specimens collected before PH and at 72 hours following PH, with five OC, five OG, and three YC samples per collection condition. In that analysis, one post-PH OG sample was excluded following quality assessment, resulting in four retained post-PH OG samples.

**Microarray data preprocessing and differential expression analysis**

Raw Affymetrix microarray intensity data (.CEL files) were processed using Bioconductor software and normalized using the robust multiarray average (RMA) method. Log expression ratios were calculated for comparisons between saline-, AABA-, and GABA-pretreated groups and their corresponding untreated controls before and after PH. Differentially expressed probe sets were identified using the archived log expression ratio threshold of 0.4 and a nominal P value of less than 0.05. Probe sets classified as absent in both baseline and experimental samples using Affymetrix Microarray Suite 5.0 (MAS 5.0) were excluded from the final differential expression lists. Hierarchical clustering was performed using Cluster 3.0, and gene-expression profiles were visualized using Java TreeView.

For the second set, Raw Affymetrix intensity files were processed and annotated using Partek software. Principal component analysis (PCA) and hierarchical clustering were used to assess overall sample relationships and identify potential outliers.One post-PH OG sample was excluded following quality assessment, and the remaining samples were subsequently renormalized. Differential probe-set expression between post-PH OG and OC liver samples was assessed using pooled t-tests implemented in Partek. Probe sets classified as unexpressed were excluded using the Bioconductor affy package. Corresponding comparative analyses were performed using samples collected before PH.

Study samples were normalized by frozen robust multiarray analysis to assess differences between various study groups [32]. Global Normalized Unscaled Standard Error was employed to assess microarray quality [33]. Differential analysis between the study groups was performed using the limma method [34] and the linear mixed model of the principal component method. The differentially expressed genes were assessed for their ability to separate the groups in an unsupervised manner, particularly OG/YC vs OC, through principal components and hierarchical clustering analyses. We applied the linear regression model [35,36] to identify candidate genes associated with GABA signaling as we described in the Supplemental Information 1.

**Cell-cycle-associated gene-expression profiling**

To investigate transcriptional alterations potentially associated with GABA-mediated hepatocyte priming, expression profiles of genes associated with cell-cycle regulation were examined across YC, OC, and OG liver samples collected before and after PH. Cell-cycle-associated genes were identified using functional annotations obtained through Ingenuity Pathway Analysis (IPA). A broad set of 851 expressed cell-cycle-associated microarray probe sets was examined across the experimental groups. A focused subset of 150 G2/M-associated expression entries was subsequently evaluated to investigate transcriptional changes potentially associated with premitotic competence and progression through mitosis. Hierarchical clustering was performed using Cluster 3.0, and resulting expression profiles were visualized using Java TreeView. Heatmaps were generated to illustrate relative gene-expression patterns, with blue representing lower relative expression and red representing higher relative expression.

**Ingenuity Pathway Analysis**

Differentially expressed genes exhibiting greater than twofold upregulation or downregulation were subjected to functional and pathway analysis using Ingenuity Pathway Analysis (IPA; QIAGEN, Redwood City, CA, USA). Genes associated with cell-cycle regulation were selected for focused functional and molecular interaction network analyses. Comparisons between OG and OC liver tissues before and after PH were performed to identify transcriptional alterations associated with GABA pretreatment and subsequent regenerative responsiveness.

Molecular interaction networks were constructed using the IPA Grow and Path Explorer tools. Network construction was filtered for direct interactions, experimentally observed or highly predicted relationships, species relevance, and exclusion of chemicals and drugs. The resulting networks were examined for associations with cell-cycle progression, checkpoint regulation, G2/M transition, mitosis, cytokinesis, and ploidy. Pathway relationships were interpreted as knowledge-base-supported molecular associations and functional predictions rather than direct experimental demonstrations of pathway activation, inhibition, or cell-cycle arrest.

Additional functional enrichment analysis of selected cell-cycle-associated genes was performed to investigate biological processes associated with GABA pretreatment and liver regeneration. The analysis examined functional categories associated with cell-cycle regulation, mitosis, DNA replication, DNA repair, chromosomal organization, and mitotic checkpoint regulation.

**Statistical analysis**

Quantitative experimental data other than transcriptomic datasets are presented as mean ± standard error of the mean (SEM), unless otherwise indicated. Individual animals were considered biological experimental units for in vivo studies. For primary hepatocyte experiments, cultures derived from independent animals were considered biological replicates. Technical replicate measurements were averaged within biological samples before group-level analysis, where applicable.

Statistical analyses in the original experimental protocols were performed using GraphPad Prism software (GraphPad Software, USA). Comparisons between two groups were performed using Student's t-tests, and comparisons involving multiple experimental factors were evaluated using two-way analysis of variance (ANOVA), as appropriate.

For retrospectively reconstructed datasets, individual labeled measurements were examined, and group means, SEM, and available sample sizes were recalculated. Duplicate copies of experimental records were not considered independent measurements. SEM was not calculated for groups or timepoints represented by a single available sample. Biological sample sizes, statistical comparisons, and significance annotations are indicated in the corresponding figure legends. A nominal P value of less than 0.05 was considered statistically significant in the original analyses.

**Data availability**

The microarray gene-expression dataset was deposited in the MIAME-compliant EMBL-EBI ArrayExpress repository under accession number E-MTAB-2810. Numerical data underlying the main and supplemental figures, reconstructed flow cytometry measurements, and additional original experimental documentation is provided as supplemental source data where available.
